# Protein language models do not share a universal latent space geometry

**DOI:** 10.64898/2026.12.14.773857

**Authors:** Alexandros Xenos, Bernadette J. Stolz, Karsten Borgwardt

## Abstract

Protein language models (PLMs) embed proteins as points in high-dimensional latent spaces that serve as input to many protein prediction tasks. However, whether PLMs trained on sequence, structure or both converge on a common representation of proteins is unknown. Here, we compare eleven latent spaces from five PLM families across six hominoid proteomes. Contrary to what is reported for large language models, we find that PLMs do not converge as model size increases: each PLM family organises proteins in its own geometry, sharing little beyond a global direction that separates structured from disordered proteins. Local neighbourhoods appear to converge, but this agreement reflects sequence homology: once detectable homologs are masked, neighbourhoods are as family-specific as the global geometry. PLMs therefore agree mainly on two signals: whether a protein is structured, and which proteins are its homologs. We exploit the agreement between the PLMs as a confidence signal when embeddings are used downstream, as in annotation transfer. Where pairwise sequence search finds no homologs, removing low-agreement transfers and combining PLMs both improve annotation transfer over the best single PLM. Our results suggest that the choice of PLM affects downstream predictions, and that combining PLMs extends annotation transfer into the remote-homology regime.

## 1 Introduction

The amino-acid sequence of a protein is the blueprint of its structure and function. Protein language models (PLMs) apply the architectures of natural-language models to amino-acid sequences, treating residues as words and proteins as sentences. Trained by self-supervision on millions of sequences, PLMs learn sequence patterns that reflect structure, function and evolutionary relationships [1–4]. The representations they learn, or embeddings, map each protein to a point in a high-dimensional latent space (the vector space of the model’s internal representations). These embeddings have become the standard input for predicting protein structure [3, 5], function [6], mutation effects [7], subcellular localization [8, 9], protein interactions [10, 11] and they are increasingly used to construct multiple sequence alignments [12, 13]. Since PLMs enable new biological discoveries, it is important to understand what biological information PLMs encode and to know when their predictions can be trusted.

PLMs differ in input modality, training objective, training data and model size. PLMs can take as input the amino-acid sequence alone [2, 3, 14], the protein structure encoded in the discrete 3Di structural alphabet [15, 16], or both [17]. However, it is currently unknown whether two PLMs represent proteins the same way: models are trained to predict masked or next amino acids, so their embeddings reflect the training objective and not a canonical representation of the proteins [18]. Many different latent spaces can satisfy the same training objective equally well, so training alone does not guarantee that different PLMs represent proteins in the same way.

Whether independently trained models converge to the same representation of their domain is an open question in machine learning, for which two hypotheses have been proposed: the ‘Platonic Representation Hypothesis’ (PRH) [19] and the ‘Aristotelian Representation Hypothesis’ (ARH) [20]. The PRH posits that models trained on different data, and even on different modalities such as images and text, eventually learn similar representations of the world, and that the similarity grows as models and datasets scale. Evidence for the PRH now extends from vision and language [21] to molecules and materials [22, 23]. The observed shared geometry is sufficient to translate text embeddings between models [24], and embeddings of fMRI signals from the visual cortex between human subjects [25], without explicitly paired data. The ARH, in contrast, posits a weaker, local form of convergence. It rests on recent work that attributes much of the global alignment to model width and depth, which both inflate similarity scores [20, 26]. Once alignment scores are corrected for the similarity expected by chance, the global convergence disappears, but models still agree on which inputs are nearest neighbours in their latent spaces. The two hypotheses thus differ not in whether models converge, but in where: in the global geometry of their representations (PRH) or only in local neighbourhoods (ARH).

Whether PLMs trained on amino-acid sequence, protein structure or both converge on a common representation of proteins has not yet been tested systematically [22]. Moreover, convergence cannot be assumed, because sequence and structure are non redundant descriptions of a protein. Although sequence determines structure, similar sequences can fold into different structures [27], and the same fold can arise from unrelated sequences [28, 29]. In this study, we test both the Platonic and the Aristotelian hypotheses by comparing eleven latent spaces from five PLM families across six hominoid proteomes (all proteins of each species). A PLM family groups models that share an architecture and training procedure and differ in size or input modality. The spaces span sequence input (ESM-2 [3] at five scales from 8 million to 3 billion parameters, ESM-C [14] at two scales, ProtT5 [2] and ProstT5 [16]), structure input (ProstT5-3Di, the ProstT5 encoder given 3Di tokens) and combined sequence and structure input (SaProt [17]). Note that we chose closely related species because most proteins then have an ortholog (the same protein in another species) in each of the other species, which allows us to assess the effect of sequence homology on convergence in a controlled way.

We find that each PLM family organises proteins in its own geometry and that alignment between families does not increase with model size. The main global structure shared by all eleven latent spaces is a linear direction that separates proteins with confident predicted structures from those with low-confidence ones. In several spaces, this is also the direction along which the proteins vary most, that is, the first principal component. Local neighbourhoods appear to converge, but this agreement reflects sequence homology: all PLMs place a protein next to its homologs, and once detectable homologs are masked, neighbourhoods are as family-specific as the global geometry. Proteins on which PLMs disagree, that is, proteins whose nearest neighbours differ between latent spaces, are more likely to lack domain annotations and have lower-confidence predicted structures than the rest of the proteins. Yet most of them have detectable homologs, and their lack of annotation is not explained by isolation in the latent space alone. Since embedding-based functional annotation of proteins infers annotations from those of a protein’s nearest neighbours, we hypothesize that agreement on those neighbours indicates reliability of annotation transfer. Transfer from the nearest neighbour is accurate in every PLM when detectable homologs are available, but its F1 score falls sharply in all PLMs once these homologs are masked. In this remote-homology regime, agreement on a protein’s neighbours across models predicts a correct transfer better than proximity within any one model. An ensemble that transfers the most-voted annotations among the eleven PLMs achieves a higher F1 score than the best performing individual model. Together, these results indicate that PLMs share readily accessible biological signals rather than a common statistical model of the protein universe. Their agreement can be leveraged to guide the annotation of proteins for which pairwise sequence search finds no homologs.

## 2 Results

To test whether different PLMs share a common representation of proteins, we compare eleven latent spaces from five model families that differ in input, training objective and scale, that is, number of parameters (Supplementary Table 2). Nine PLMs take amino-acid (AA) sequence as input: ESM-2 at five model sizes (8M, 35M, 150M, 650M and 3B parameters), ESM-C (300M and 600M), ProtT5 and ProstT5. The input to SaProt is the AA sequence together with 3Di tokens, which describe tertiary interactions of each residue, and the input to ProstT5 can also be 3Di tokens alone (ProstT5-3Di). We embed the proteomes of six hominoids, that is, human and five other apes (chimpanzee, bonobo, gorilla, orangutan and gibbon), whose dense one-to-one orthologs let us assess the role of homology in the protein representations. With one isoform per gene, this yields 107,739 gene representatives, of which 92.9% (100,128) have embeddings in all eleven spaces (Fig. 1b, Supplementary Table 1). All comparisons use this common set of proteins where each protein is represented by the mean-pooled last-layer embedding of each model (Methods).

**Fig. 1.**
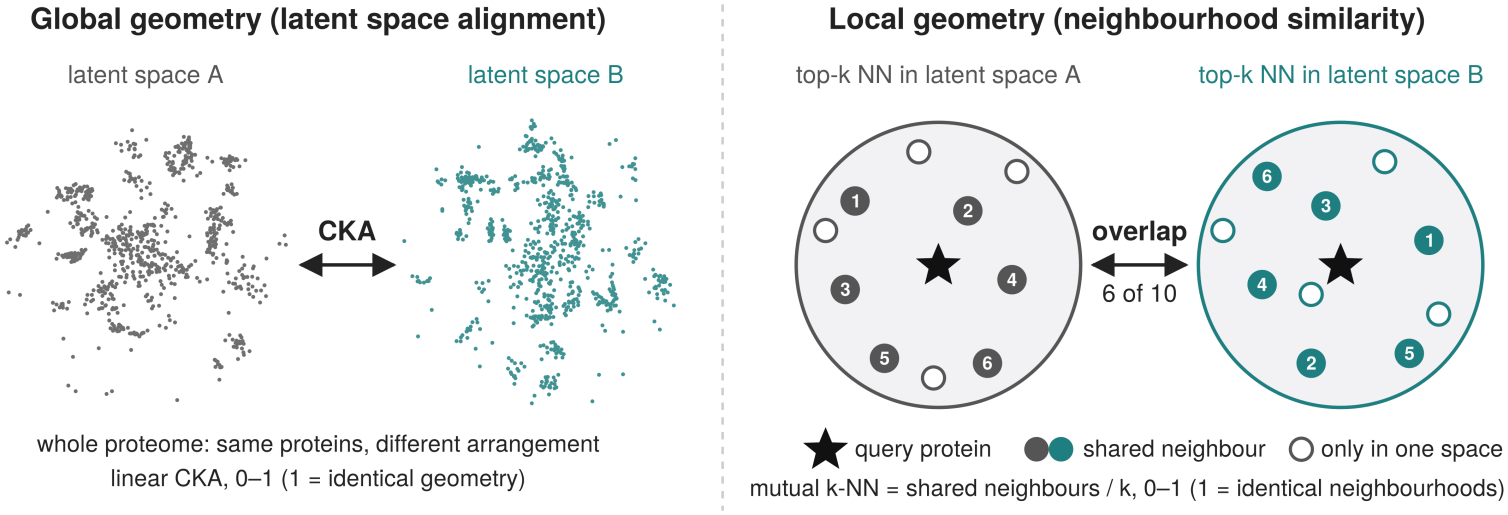
Two levels of comparison between PLM latent spaces. Left, global latent space geometry is compared by linear centered kernel alignment (CKA), which ranges from 0 to 1 and is 1 for geometries that differ only by rotation and isotropic rescaling. Right, local geometry is compared by mutual *k*-Nearest-Neighbour (mKNN) similarity: the fraction of the *k* nearest neighbours of a query protein in one space that are also among its *k* nearest neighbours in the other. mKNN ranges from 0 to 1 and is 1 for identical neighbourhoods.

### 2.1 PLM latent spaces are family-specific and do not converge with scale

We first compare the global geometry of all 55 pairs of latent spaces using linear centred kernel alignment (CKA; Fig. 1 and Methods, equation (1)). CKA ranges from 0 for unrelated geometries to 1 for geometries that differ only by rotation and isotropic rescaling. Intuitively, CKA measures whether two spaces preserve the relative distances between proteins. Contrary to the Platonic Representation Hypothesis, we observe that PLM latent spaces do not converge globally but align mainly within a model family: mean CKA is 0.61 for the 12 within-family pairs and 0.43 for the 43 cross-family pairs (Fig. 2a). The difference in alignment within and between PLM families is statistically significant (exact one-sided *P* = 0.002; Methods). Within a family, alignment is highest between models of neighbouring scale, 0.87 for ESM-2 (650M) and ESM-2 (3B) and 0.89 for the two ESM-C models, whereas ESM-2 (8M) and ESM-2 (3B) reach only 0.26. Across families, ESM-2 (3B) and ESM-C (600M) align at 0.26 despite sharing input modality and training objective.

**Fig. 2.**
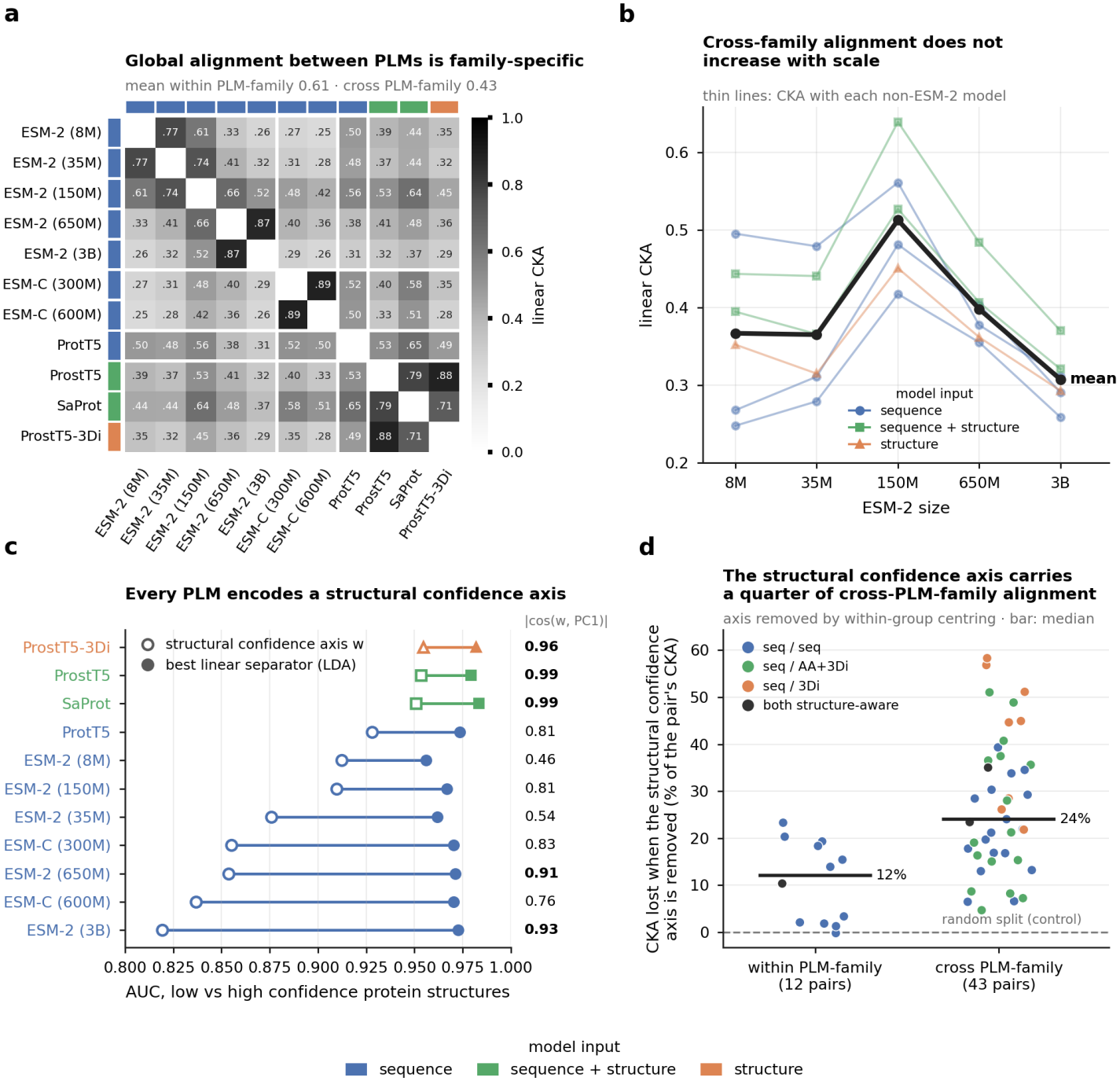
Latent space geometry is family-specific, and the shared part is a structural-confidence direction. **a**, Linear centered kernel alignment (CKA) between the eleven latent spaces on the 100,128 proteins of the six hominoid proteomes, ordered by model family. **b**, Mean cross PLM-family CKA of each ESM-2 size against the other families (thin lines, individual models; log-scaled x axis, number of parameters). Error bars, represent 95% bootstrap confidence intervals over proteins (n = 1,000 resamples). **c**, Every PLM encodes a direction separating structured from disordered proteins. Bars show the cross-fitted AUROC (five folds, with all orthologs of a gene assigned to the same fold) for separating low-confidence (AlphaFold mean pLDDT *<* 70, n = 37,737) from confident (pLDDT *≥* 70, n = 62,391) proteins by projection onto the mean-difference direction *w* (filled). Open bars show the AUROC of a shrinkage linear discriminant, an upper bound on what any single linear direction can separate. Numbers at right give *|* cos(*w,* PC1)*|*, bold where *≥* 0.9. **d**, Fraction of CKA removed by projecting *w* out of both spaces, for within PLM-family (n = 14) and cross PLM-family (n = 41) pairs, against a random direction (grey). Boxes show the median and inter-quartile range and whiskers the range.

Scale does not bring PLM families together. Mean alignment of ESM-2 with the other families rises from 0.37 at 8M to 0.51 at 150M and then falls to 0.31 at 3B; from 150M to 3B it falls from 0.56 to 0.31 against ProtT5 and from 0.64 to 0.37 against SaProt (Fig. 2b). These results do not depend on the similarity measure.

Calibrating CKA against a permutation null, which has been reported to remove apparent convergence in other domains [20], changes the values by less than 0.001 (Supplementary Fig. 3). The orthogonal Procrustes score, which measures how closely one space can be rotated onto the other, ranks the 55 pairs similarly (Spearman’s *ρ* = 0.85; Methods). In multidimensional scaling projections of 1 − CKA and of the Procrustes distance, the eleven spaces group by family (Supplementary Figs. 1a and 4).

The family-specific geometry is also visible within each latent space. Mean cosine similarity between random protein pairs, which is 0 for an isotropic space, is 0.85–0.94 in the five ESM-2 spaces and 0.68–0.71 in the two ESM-C spaces (Supplementary Fig. 1b). ProtT5 is the most isotropic space (0.39), and the three structure-aware spaces lie between it and the ESM families (0.61–0.67). The spaces also differ in how their variance is distributed. The first principal component carries 39–49% of the variance in ESM-C and the two largest ESM-2 spaces, 23–30% in the smaller ESM-2 and the structure-aware spaces, and 10% in ProtT5 (Supplementary Fig. 1c). Thus, the internal geometry of a latent space, and therefore its alignment with other spaces, depends largely on the model family.

### 2.2 All PLMs share a structural-confidence axis, beyond which global geometry is PLM family-specific

Beyond the alignment within PLM families, we observe that the three latent spaces derived from PLMs trained with structural information (SaProt, ProstT5 and ProstT5-3Di) also align across families: SaProt reaches a CKA of 0.79 with ProstT5 and of 0.71 with ProstT5-3Di (Fig. 2a). In contrast, ProtT5 and ProstT5 reach only 0.53, although ProstT5 was fine-tuned from ProtT5. Because the structure-aware PLMs were trained on AlphaFold-predicted structures, in which well-folded and disordered proteins differ, we hypothesize that their alignment reflects how confidently the structure of a protein is predicted. To test this, we split the proteins by the mean predicted local distance difference test (pLDDT) of their AlphaFold structures, which ranges from 0 to 100, with values of 70 or more indicating a confident prediction. Mean CKA is higher on the full protein set (0.47) than among confident proteins alone (0.38; pLDDT ≥ 70, *n* = 62,391) or low-confidence proteins alone (0.44; pLDDT *<* 70, *n* = 37,737). This suggests that part of the alignment comes from a direction that separates the two groups.

We therefore define, in each space, the ‘structural-confidence axis’ *w* as the difference between the mean embeddings of low-confidence and confident proteins (Methods). We find that this axis separates the two groups in every PLM, with a cross-fitted AUROC of 0.82–0.96 (0.5 for chance; Fig. 2c). The axis tracks pLDDT more closely than protein length or UniRef50 family depth: partial Spearman’s |*ρ*| is 0.57–0.89 with pLDDT and at most 0.36 with either confound (Supplementary Fig. 2b). It is also the dominant direction of several spaces. It coincides with the first principal component in the three structure-aware spaces (| cos(*w,* PC1)| = 0.96–0.99) and carries 27–37% of the variance in ESM-C and the large ESM-2 spaces, but only about 8% in ProtT5 (Supplementary Fig. 2a).

This single axis carries about a fifth of the alignment between PLMs. Removing it out of every space lowers CKA by a median of 12% for within-family pairs and 24% for cross-family pairs, and by up to 58% for pairs of a sequence and a structure-aware space, against ∼0% for a random direction (Fig. 2d). The alignment among the structure-aware spaces weakens (ProstT5-3Di–SaProt 0.71 → 0.46; ProstT5–SaProt 0.79 → 0.60), whereas the alignment between PLMs of adjacent sizes within a family (for example, ESM-2 650M and 3B, or the two ESM-C models) barely changes (≤ 0.03). Removing the low-confidence proteins instead of estimating a direction gives the same result (mean CKA −0.086, against 0.000 for a size-matched random removal; Supplementary Fig. 5). Together with the low alignment between PLM families (Fig. 2a,b), these results indicate that PLM families share little global geometry beyond a single direction of structural confidence.

### 2.3 Local neighbourhoods agree only through shared homology

Spaces that differ globally may still agree locally, as the Aristotelian Representation Hypothesis posits. To test this, we compared the local geometry of the eleven latent spaces using the mutual *k*-Nearest-Neighbour (mutual kNN) similarity, which ranges from 0 to 1, with 1 for identical neighbourhoods (Fig. 1 and Methods, equation (4)). Intuitively, it asks whether a protein has the same *k* nearest neighbours in two spaces. Note that, despite their high dimensionality, these latent spaces do not suffer from distance concentration [30]: nearest and farthest distances are well separated in every PLM (Supplementary Fig. 6), so neighbour-based measures remain informative.

We find that neighbourhoods appear to agree: between sequence-based spaces, mutual kNN similarity rises from 0.55 at *k* = 1 to a peak of 0.82 at *k* = 4–5 and declines thereafter. The PLM pairs involving structure-based spaces follow the same curve at lower values (Fig. 3a; all 55 pairs in Supplementary Fig. 7). The peak of the mutual kNN similarity coincides with the size of an ortholog group across the six species in our dataset. Each protein therefore has at most five orthologs, one ortholog in each of the other species (Supplementary Fig. 8). The five nearest neighbours of a protein are indeed its orthologs in every PLM, the fraction of neighbours that are orthologs (precision) is 0.95–1 up to *k* = 4, and the fraction of orthologs recovered (recall) is 0.82–0.9 at *k* = 5 (Fig. 3b). Beyond *k* = 5, the neighbours are enriched for proteins of the query’s own species (Supplementary Fig. 9). These are most likely paralogs, that is, related proteins within the same species that originated from gene duplication. Our results indicate that the local agreement is mainly agreement on orthologs.

**Fig. 3.**
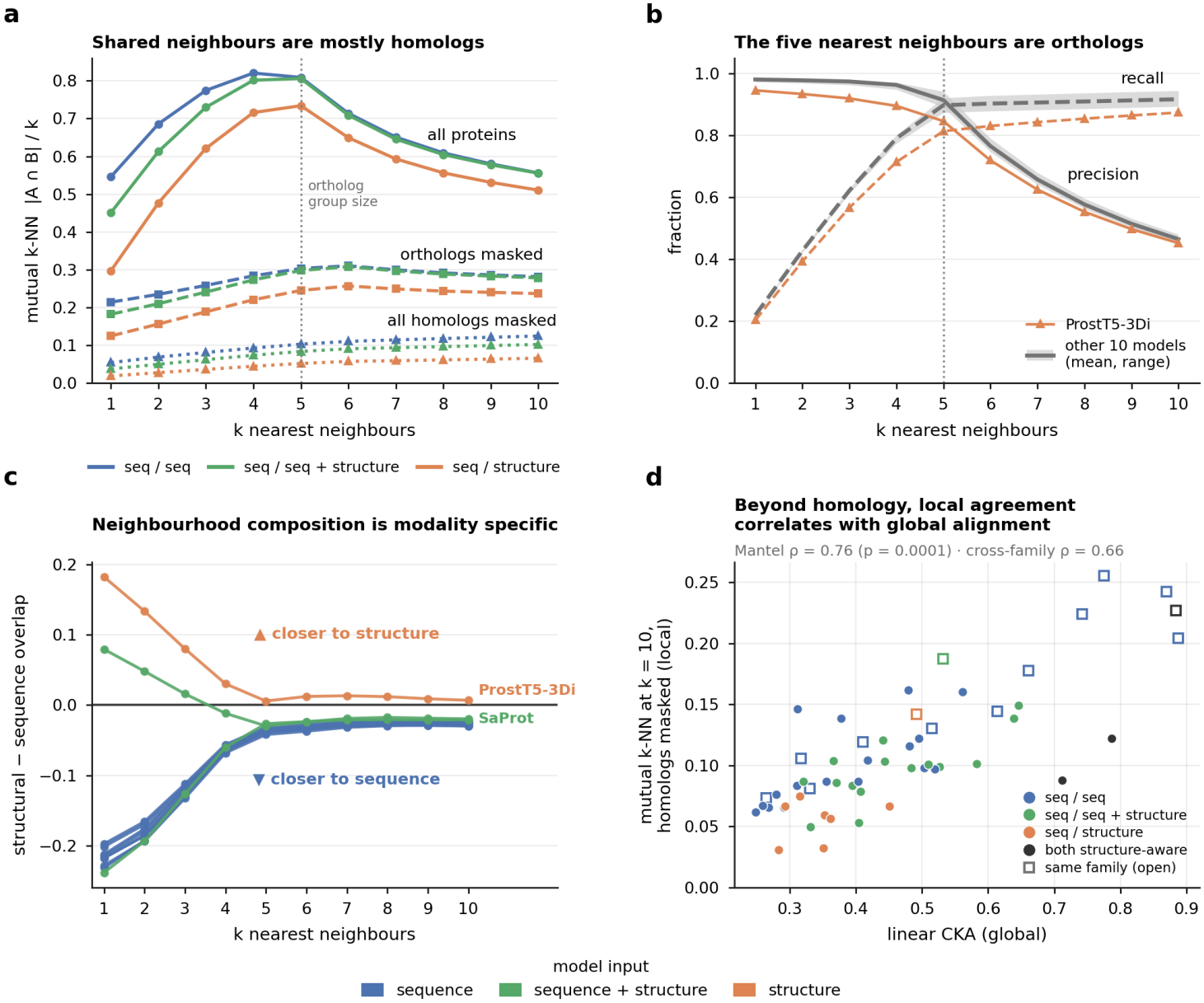
Local agreement between PLMs is shared homology. **a**, Mutual *k*-nearest-neighbour similarity between pairs of latent spaces for *k* = 1–10, averaged over the 100,128 proteins and over the pairs in each modality grouping (sequence/sequence, n = 28 pairs; sequence/AA+3Di, n = 16; sequence/3Di, n = 8). The style of the the lines shows the candidate set: solid, all candidates; dashed, orthologs masked (same gene symbol); dotted, detectable homologs masked (any MMseqs2 hit, E *<* 10*^−^*^3^, symmetrised). The vertical line marks *k* = 5, the maximum number of orthologs a protein has across the six species. **b**, Precision (solid) and recall (dashed) of orthologs among the *k* nearest neighbours. ProstT5-3Di, is shown separately (orange) because it has the lowest ortholog recall (recall *∼*0.82 at *k* = 5). The dark line and the band show the mean and range of the other ten PLMs. **c**, Overlap of each PLM’s *k* nearest neighbours with the ten nearest structural neighbours (MMseqs2 on 3Di) minus the overlap with the ten nearest sequence neighbours (MMseqs2 on amino acids); one line per PLM, coloured by input modality. Positive values indicate that a space agrees more with the 3Di search than with the amino-acid search. **d**, Correlation of global and local agreement across the 55 model pairs: linear CKA (Fig. 2a) against mutual *k*-nearest-neighbour similarity at *k* = 10 with detectable homologs masked. The correlation is measured across all 55 pairs (Mantel test with 10,000 permutations, Spearman *ρ* = 0.76) and across the 41 cross-family pairs alone (*ρ* = 0.66). Colour marks the modality pairing and open squares, the pairs within a PLM family.

Within the ortholog group, the ranking of neighbours depends on the input modality. We compare the neighbours in each space with two reference neighbour lists, obtained by MMseqs2 search on AA sequences and on 3Di sequences, and report the overlap with the structure reference minus that with the sequence reference. The nearest neighbours in sequence-based spaces are closer to the sequence reference (overlap difference −0.20 to −0.24 at *k* = 1), whereas those of ProstT5-3Di are closer to the structure reference (+0.18) and those of SaProt lie inbetween (+0.08; Fig. 3c). ProstT5 and ProstT5-3Di share weights and differ only in input, which suggests that neighbourhoods follow the input rather than the training objective.

Beyond detectable homology, the remaining local agreement is family-specific. Masking the orthologs lowers the mutual kNN similarity at *k* = 10 from 0.56 to 0.28, and masking all detectable homologs (any pairwise MMseqs2 hit at *E <* 10*^−^*^3^) lowers it to 0.12, with the pairs involving structure-based spaces at 0.07–0.10 (Fig. 3a). The residual mutual kNN similarity correlates with the global alignment of the two spaces (Spearman *ρ* = 0.76, Mantel test with 10,000 permutations over the 55 pairs; cross-family pairs alone, *ρ* = 0.66; Fig. 3d). Cross-family pairs share only 0.03–0.15 of their non-homologous neighbours, against 0.20–0.26 for PLMs of neighbouring scale within a family. Unlike the global alignment, local agreement is not driven by low-confidence proteins: removing them changes the overlap by 0.011 (Supplementary Fig. 5). Local agreement between PLMs is therefore largely agreement on homologs. Beyond detectable homology, local and global geometry are both family-specific, which suggests that neither hypothesis holds for PLMs in its strong form.

### 2.4 Proteins on which PLMs disagree are poorly characterised

To characterise the proteins on which PLMs disagree, that is, whose nearest neighbours differ between latent spaces, we counted for each protein how many of its ten nearest neighbours are shared between two latent spaces. We define the representational disagreement *U* of a protein as 1 − shared*/*10, averaged over the 55 PLM pairs (Fig. 1 and Methods, equation (6)). *U* is 0 when all spaces return the same ten neighbours and 1 when none are shared. We find that proteins with few shared neighbours more often lack a domain annotation. Proteins sharing 0–1 neighbours between two spaces are 3.5–6× enriched for lacking any Pfam or CATH domain, depending on the input modalities of the pair (pool rate 3.7%). The enrichment falls below 1× from ∼4 shared neighbours and reaches 0.1–0.3× at 10 (Fig. 4a). The same proteins have a median AlphaFold pLDDT of 60–68, against 75 for the pool and 76–80 for proteins whose neighbourhoods fully agree (Fig. 4b). Disagreement between PLMs thus flags proteins with missing domain annotation and with lower structural confidence.

**Fig. 4.**
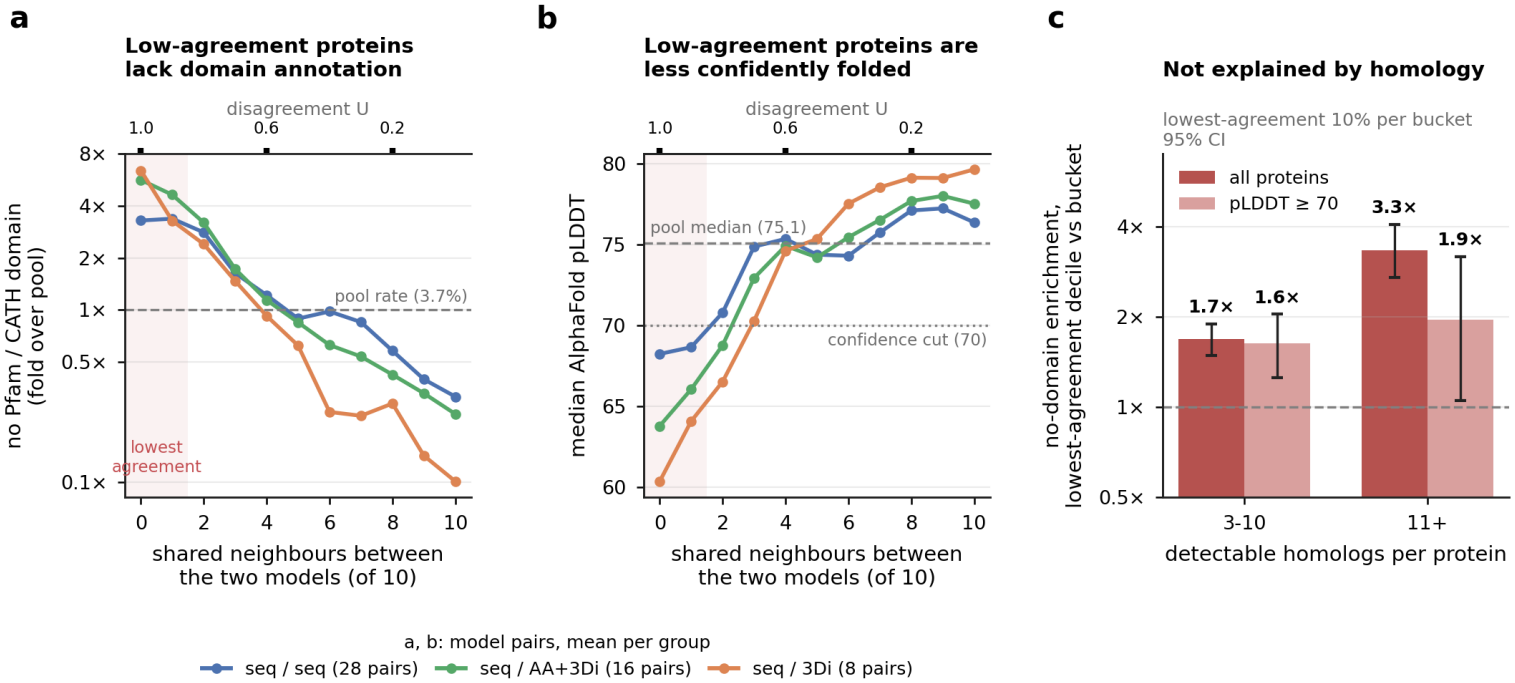
Disagreement between PLMs marks poorly characterised proteins. Disagreement *U* is 1 *−* shared*/*10 for the ten nearest neighbours of a protein in two latent spaces (Fig. 1), averaged over the 55 model pairs. In Panels **a** and **b** the x axis is the number of shared neighbours for one pair before averaging, with the corresponding per-pair *U* on the top axis, and the shaded band marks proteins with 0–1 shared neighbours. **a**, Enrichment for missing domain annotation against the number of shared neighbours: the fraction of proteins without any Pfam or CATH domain at each number of shared neighbours, divided by the pool-wide fraction (3.7%). Lines are averages over the pairs in each modality grouping (sequence/sequence, n = 28; sequence/AA+3Di, n = 16; sequence/3Di, n = 8). The dashed line marks the pool rate, a fold change of 1. **b**, Median per-protein pLDDT (AlphaFold confidence, averaged over residues) against the number of shared neighbours, grouped as in Panel **a**. The dashed line marks the pool median (75.1) and the dotted line the confidence threshold (pLDDT = 70). **c**, Enrichment for missing domain annotation of the 10% of proteins with the most inconsistent neighbourhoods (top decile of *U* within each bin), relative to the rate in their bin. Bins are proteins with 0–2, 3–10 and 11 or more detectable homologs (no-domain rates 58%, 10% and 1%), shown for all proteins and for confident proteins (pLDDT *≥* 70). Error bars shows 95% confidence intervals from bootstrap over genes and dashes, the maximum enrichment possible given the bin rate.

This association could simply reflect how many homologs a protein has. Proteins with few detectable homologs are less often annotated, because Pfam and CATH are homology-based, and they also show higher disagreement between PLMs (Spearman’s *ρ* = −0.30 between *U* and the number of detectable homologs). We therefore bin proteins by their number of detectable homologs and, within each bin, calculate the enrichment by dividing the percentage of unannotated proteins in the top decile of *U* by the percentage of unannotated proteins in the whole bin. Disagreement adds no information among near-orphan proteins with 0–2 homologs (0.9×; 58% unannotated), but the top decile is 1.7× enriched for unannotated proteins among those with 3–10 homologs (10% unannotated) and 3.3× among those with 11 or more (1% unannotated; Fig. 4c).

Isolation in the latent space could also confound this association: a protein that lies far from all others has no well-defined neighbours, so PLMs could disagree on it for that reason alone. We therefore test whether the enrichment persists among proteins that are not isolated, with isolation measured by the distance to the third-nearest neighbour from another gene. It does: proteins with high disagreement that are not isolated remain 2.8–3.9× enriched for unannotated proteins (Supplementary Fig. 10). Disagreement between PLMs therefore carries information about poorly characterised proteins beyond their number of detectable homologs and their isolation in a single latent space.

### 2.5 Agreement between PLMs is a confidence signal for annotation transfer

Representational disagreement has a direct consequence for embedding-based annotation transfer, which copies the labels of the nearest annotated neighbour of a protein. For proteins with high disagreement (inconsistent neighbourhoods), the nearest neighbour is an ortholog in only 27% of cases, against 90% for all other proteins (Supplementary Table A2), so proximity in a single space is no guarantee of a reliable annotation source. To measure how transfer quality depends on sequence homology, we assign each of 94,636 Pfam-annotated query proteins the families of its nearest annotated neighbour in each PLM latent space. We evaluate three scenarios: all proteins as candidates, orthologs masked, and all detectable homologs masked. We score each transfer by the F1 score between transferred and true families (0–100; Methods). Transfer is near-perfect with all proteins as candidates (median F1 over the eleven PLMs, 98). The median falls to 64 with orthologs masked (range over PLMs, 53–73) and to 17 once all detectable homologs are masked (8–24; Fig. 5a). Transfer of CATH superfamilies and folds shows the same dependence on detectable homologs (Supplementary Fig. 11a,d).

**Fig. 5.**
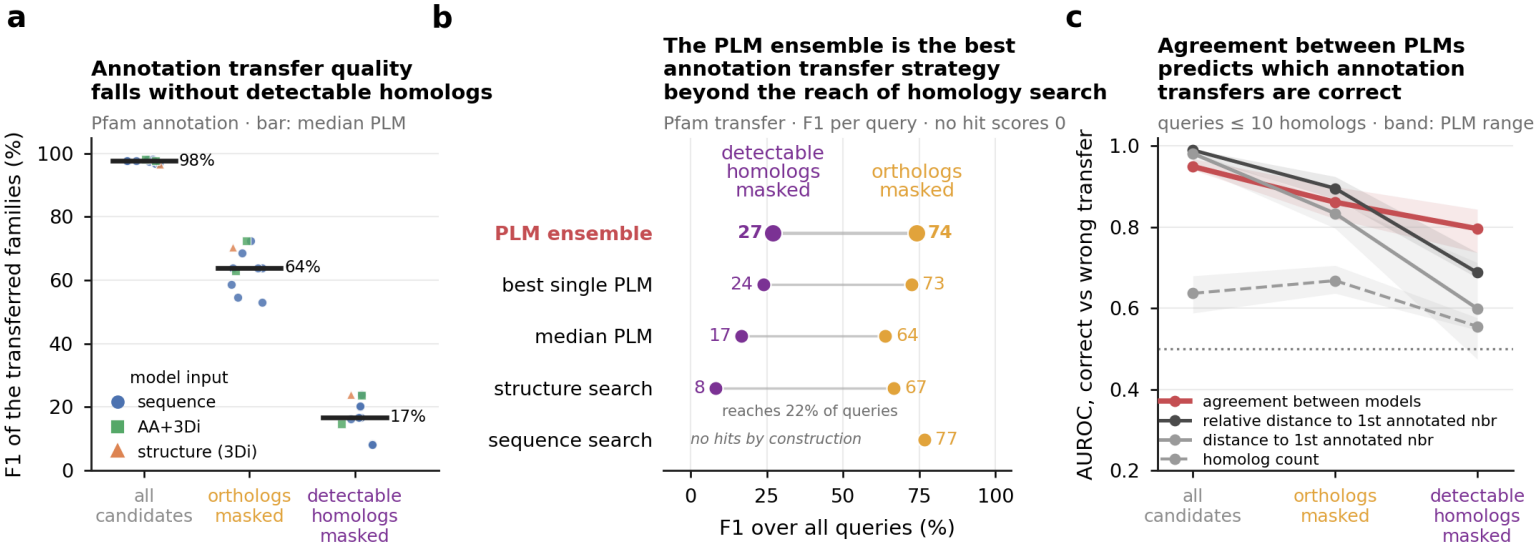
Agreement between PLMs is a confidence signal for annotation transfer where pairwise sequence search fails. **a**, Annotation transfer quality of each PLM. Each of 94,636 query proteins with at least one Pfam family is annotated with the families of its nearest annotated neighbour in the PLM’s latent space. The transfer is scored by the F1 between transferred and true families. Colour indicates the candidate set: grey, all proteins; orange, orthologs masked; purple, detectable homologs masked. Points show the mean F1 per PLM and bars the median over the eleven PLMs. **b**, F1 of four transfer strategies at full coverage, with detectable homologs masked (purple) and with orthologs masked (orange). The annotation strategies are the PLM ensemble, the best single PLM, the median single PLM, and structure search (MMseqs2 on 3Di). In the ensemble, each PLM votes for the families of its nearest annotated neighbour, and every family with more than half the votes of the top-voted family is transferred. Note that confidence intervals are narrower than the markers and are therefore reported here rather than drawn: ensemble minus best single PLM, paired bootstrap over ortholog groups, results in an increase of +3.2 F1 (95% CI 2.9–3.4) with detectable homologs masked and +1.7 (1.4–1.9) with orthologs masked. **c**, AUROC for predicting whether a transfer is correct, that is, it shares at least one family with the query, on queries with *≤* 10 detectable homologs under the three candidate sets of **a**. Four scores are compared: agreement between PLMs, a value between 0 and 1 equal to the average share of the transferring PLM’s ten nearest neighbours that each other PLM also lists; the query’s relative distance to its nearest neighbour (distance to the first neighbour divided by that to the tenth); the raw distance; and the number of detectable homologs. The line shows the median over the eleven PLMs and the band shows the range.

We hypothesize that agreement between models on the neighbourhood of a query protein indicates whether a transfer can be trusted. For a transfer made by one PLM, we define agreement as the fraction of its ten nearest neighbours that another PLM also retrieves, averaged over the other ten PLMs (Methods). Agreement ranges from 0 to 1 and is the complement of the disagreement *U* restricted to the pairs that involve the transferring PLM. We count a transfer as correct if it shares at least one family with the query. Embedding distance, the standard confidence signal for annotation transfer, is distorted by the anisotropy of PLM latent spaces [31]. As a baseline, we therefore use a relative distance: the distance to the nearest annotated neighbour divided by the distance to the tenth neighbour (Methods). In the remote-homology regime (queries with ≤ 10 detectable homologs, all of them masked), agreement predicts whether a transfer is correct with a median AUROC of 0.80, against 0.69 for the relative distance of the query to its nearest annotated neighbour; it is the best signal in all eleven PLMs (Fig. 5c). Note that when homologs are available, relative distance remains the better predictor. Agreement is likewise the best signal in the remote-homology regime for transfers of CATH superfamilies and folds (Supplementary Fig. 11c,f), and when queries are stratified by the size of their UniRef50 cluster (Supplementary Fig. 12). The signal therefore holds for proteins that are rare not only within the six proteomes but across UniProt.

Each of the eleven PLMs votes for the families of its nearest annotated neighbour, and the ensemble transfers the top-voted family together with every other family that receives more than half of the votes of the top-voted family. With detectable homologs masked, the ensemble reaches an F1 of 27, compared to 24 for the best single PLM, 17 for the median PLM and 8 for structure search with MMseqs2 on 3Di, which returns a hit for only 22% of these queries (Fig. 5b). The gain over the best single PLM is +3.2 F1 (95% CI 2.9–3.4, paired bootstrap over ortholog groups) and replicates for CATH superfamilies (+3.7) and folds (+2.9; Supplementary Fig. 11b,e). Discarding the 75% of transfers with the lowest agreement raises the ensemble to ∼57 F1 and the best single PLM to ∼42 (Supplementary Fig. 13). Together, these results show that agreement between PLMs is a usable confidence measure in the remote-homology regime, where pairwise sequence search returns no hits and the nearest-neighbour distance of a single model is unreliable.

## 3 Discussion

We compare the geometry of eleven latent spaces from five PLM families and find that PLMs do not converge on a shared representation of proteins. Their global alignment does not increase with the number of model parameters, and the main structure that all spaces share is a single direction that separates proteins by structural confidence. This contrasts with the convergence reported for vision and language models [19, 21, 24] and for molecules and materials [23]. PLMs differ from these models in two aspects. First, an image and its caption are views of the same object, whereas sequence and structure are non redundant modalities [28, 29]. Similar sequences can fold into different structures [27], and unrelated sequences can have the same fold, so proteins that are close in structure are not necessarily close in sequence, and vice versa. Sequence and structure therefore define different neighbourhoods over the same proteins, consistent with our observation that a PLM’s neighbourhoods follow its input modality (Fig. 3c). Second, the training objective, which drives representational similarity [18], differs among the PLMs compared here: they span masked-language modelling, span denoising and translation between sequence and structure. Differences in modality and objective also exist among vision and language models, which nevertheless converge as they scale. For PLMs, our results indicate that increasing model size alone is not sufficient.

We also show that local neighbourhoods appear to converge, but the agreement can be attributed to detectable homologs. In every latent space, the five nearest neighbours of a protein are its orthologs, followed by same-species proteins that are probably paralogs. This is consistent with the established use cases of PLM embeddings: detecting remote homologs and transferring annotations beyond the reach of sequence alignment [6, 32–34], both of which rely on homology. A recent preprint reports strong local alignment between sequence- and structure-based PLMs [22], based on a single random sample of 50,000 structures from the Protein Data Bank (PDB) without control for species or sequence redundancy. In contrast, we systematically compare eleven latent spaces across six complete proteomes and control for homology explicitly. We observe that local alignment is stronger between two sequence-based PLMs than between a sequence-based and a structure-based PLM. However, once detectable homologs are masked, neighbourhood similarity falls sharply for all pairs of PLMs, regardless of their input modality, and the residual agreement is as PLM family-specific as the global geometry. PLMs therefore exhibit neither the global convergence with model size that the Platonic hypothesis predicts nor, beyond homology, the local convergence that the Aristotelian hypothesis predicts. What the models share is homology and structural confidence, not a common statistical model of the protein universe.

Disagreement between PLMs is nonetheless a usable signal. Proteins on which the models disagree are enriched for missing domain annotation and low structural confidence. The enrichment persists among proteins with many detectable homologs and with confidently predicted structures, and isolation in latent space does not explain it alone. Disagreement therefore carries information beyond these three properties. A recent per-protein uncertainty score for PLM embeddings, which measures how close the embedding of a protein lies to those of random sequences, likewise assigns the highest uncertainty to disordered and poorly predicted proteins [35]. One possible explanation is that a PLM represents a protein well only when its homologs are present in the training data [36]; where they are not, each PLM may place the protein according to its own geometry.

Agreement between PLMs, in turn, predicts whether a transferred annotation is correct. In the absence of detectable homologs, where pairwise sequence search returns no hits, agreement separates correct from incorrect annotation transfers with a higher AUROC than the distance of the transferring PLM to its nearest annotated neighbour, including for proteins with few known relatives (members of small UniRef50 clusters). Note that when homologs are available, this distance remains the better predictor. Without detectable homologs, an ensemble of PLMs also transfers Pfam and CATH labels with a higher F1 score than the best single model, without selecting a PLM in advance, and its advantage widens as transfers with low agreement are removed. Absolute F1 scores nevertheless remain low without detectable homologs. Two practical consequences follow. First, the choice of PLM is a scientific variable. For instance, two PLMs from the same PLM-family can agree on 90% of a protein’s neighbours, whereas two from different PLM-families can agree on 10%. A distance-based result obtained in one latent space, such as a cluster, a nearest neighbour or an outlier, should therefore be reproduced in a PLM from another family before it is interpreted. Second, the lack of convergence can be leveraged: agreement between PLMs indicates which transferred annotations are more likely to be correct, and combining PLMs helps most in the remote-homology regime where each alone is least reliable.

In this study, we characterise protein representations from the mean-pooled last hidden layer, the representation most commonly used for downstream tasks. Which layer is most informative depends on the task [37, 38] and therefore intermediate layers may align differently. To assess the role of sequence homology in the geometry of the latent spaces, we use six closely related proteomes, in which most proteins have an ortholog in each of the other species. Whether our findings extend to more distant species, where orthologs are more divergent and ortholog groups less complete, remains to be tested. We define the remote-homology regime by pairwise MMseqs2 search within these proteomes. A query with few detectable homologs is therefore a proxy for an orphan protein, and profile-based search may detect homologs that we treat as absent. We evaluate annotation transfers with Pfam and CATH labels, which are themselves homology-based and may be incomplete. Within these limits, our results suggest that PLMs have not converged on a shared representation of the protein universe but offer complementary ones, and that their agreement provides a label-free confidence signal for annotating proteins beyond the reach of pairwise sequence search.

## 5 Methods

### 5.1 Proteomes and protein sets

#### Reference proteomes

We collected the reference proteomes of six hominoid species (superfamily Hominoidea) from UniProt [39] (retrieved 11 March 2026): human (*Homo sapiens*), chimpanzee (*Pan troglodytes*), bonobo (*Pan paniscus*), gorilla (*Gorilla gorilla gorilla*), Sumatran orangutan (*Pongo abelii*) and northern white-cheeked gibbon (*Nomascus leucogenys*). The human proteome comprises 20,395 proteins, all from the manually reviewed Swiss-Prot section. The other five range from 37,305 to 45,525 proteins each, mostly from the unreviewed TrEMBL section. Because the five non-human proteomes list several entries per gene (isoforms and fragments), we kept one representative per protein-coding gene. Within each species, entries were grouped by UniProt gene name (GN) and the longest sequence was retained, with ties broken in favour of Swiss-Prot entries and then the smallest accession. Entries without a gene name (25,712) were discarded, giving 107,739 gene representatives. Before this step, the ape proteomes have lower within-species pairwise similarity than the human proteome, reflecting their isoforms and fragments. Following this step, the distribution of pairwise similarity is the same in the five TrEMBL proteomes as in the Swiss-Prot human proteome (Supplementary Fig. 14). Protein and representative counts per species are shown in Supplementary Table 1.

#### Protein structures, structural confidence and 3Di sequences

We collected predicted protein structures from the AlphaFold Database [40] (v6, accessed March 2026). Per-protein structural confidence is the global pLDDT (mean over residues) of the model and proteins are classified as confident (pLDDT ≥ 70, n = 62,391) or low-confidence (pLDDT *<* 70, n = 37,737). Note that the structure-based PLMs do not take as input protein structures directly but their 3Di representation, a sequence over a 20-letter structural alphabet in which each residue is encoded by the geometry of its local environment [15]. 3Di sequences were derived from the same AlphaFold models with Foldseek [15] (development build 8dc75c74 of 10 March 2026, after release 10).

#### Analysis pool

The analysis pool (hereafter, the pool) consists of the 100,128 gene representatives (92.9% of 107,739 gene representatives) for which all eleven latent spaces generate a gene embedding. From the gene representatives, we excluded 7,209 proteins without an AlphaFold model, and hence without a 3Di sequence, and 402 proteins whose 3Di and amino-acid sequences differ in length, because SaProt requires them to match. All our analyses use this pool.

#### Orthologs and detectable homologs

Orthologs are defined as proteins of different species sharing a UniProt gene name. The pool has one representative per gene and species, so each protein has at most five orthologs. Ortholog definitions based on Ensembl Compara one-to-one and all-type orthologs yield consistent results (Supplementary Fig. 15). Detectable homologs were defined by an all-against-all MMseqs2 search [41] (version 18-8cc5c) within the pool (`-s 5.7 -e 1e-3 --max-seqs 5000`, no coverage threshold). The hit graph was symmetrised, so a hit in either direction counts, and the set of detectable homologs of a protein includes its orthologs.

#### Domain annotations

We collected Pfam [42] and CATH [43] domain annotations from the cross-referenced databases section of UniProtKB [39] (retrieved 15 May 2026). The annotation coverage per species is given in Supplementary Table 1. A protein with neither a Pfam nor a CATH domain is classified as ‘without domain annotation’ (3.7% of the pool).

**Table 1.** The six ape proteomes. Number of proteins in each UniProt reference proteome, number of gene representatives (longest isoform per gene), and the percentage of gene representatives with at least one Pfam family or CATH domain. Species are given by common name, their corresponding scientific names are *Homo sapiens* (human), *Pan troglodytes* (chimpanzee), *Pan paniscus* (bonobo), *Gorilla gorilla gorilla* (gorilla), *Pongo abelii* (orangutan) and *Nomascus leucogenys* (gibbon).

| Species | Source | Proteins | One isoform per gene | Pfam (%) | CATH (%) |
|---|---|---|---|---|---|
| Human | Swiss-Prot | 20,395 | 20,175 | 92.8 | 75.8 |
| Chimpanzee | TrEMBL | 45,525 | 18,926 | 88.3 | 75.1 |
| Bonobo | TrEMBL | 39,740 | 15,730 | 88.3 | 75.4 |
| Gorilla | TrEMBL | 41,708 | 17,098 | 87.9 | 74.8 |
| Orangutan | TrEMBL | 37,305 | 18,428 | 90.7 | 76.1 |
| Gibbon | TrEMBL | 37,534 | 17,382 | 87.9 | 75.0 |
| Total | UniProt | 222,207 | 107,739 |  |  |

### 5.2 Protein language models (PLMs)

In this study, we compare eleven latent spaces from pretrained PLMs, grouped into five model families:

1. ESM-2 [3] at 8M, 35M, 150M, 650M and 3B parameters
2. ESM-C [14] at 300M and 600M parameters
3. ProtT5 [2] (ProtT5-XL-U50)
4. ProstT5 [16], given either amino-acid input (prefix <`AA2fold`>) or 3Di input (prefix <`fold2AA`>; referred to as ProstT5-3Di)
5. SaProt [17] (650M), which reads amino acids and 3Di tokens jointly and was pretrained on AlphaFold2-predicted structures.

We run all models with their reference implementations and publicly released weights: ESM-2, ProtT5, ProstT5 and SaProt are loaded from the HuggingFace Hub with the `transformers` library, and ESM-C with the `esm` SDK. All embeddings were computed in full (fp32) precision on a single NVIDIA H100 PCIe (80 GB). Sequences were sorted by length and batched under a budget of 8,000 residues per forward pass (4,000 for ESM-2 3B, 16,000 for SaProt); the ESM C SDK processes one sequence at a time. We embedded the complete proteomes (222,207 proteins) before reducing them to one protein per gene; this took between 0.2 h (ESM-2 8M) and 8.0 h (ESM-2 3B) per model and about 30 GPU hours in total, so embedding only the 100,128 proteins analysed here would take roughly 13 GPU hours. Note that for the T5 models only the encoder was used.

For each protein, we generated one embedding per model as the mean of the final-layer residue embeddings, excluding special tokens as in each reference implementation (CLS/BOS, EOS and the ProstT5 prefix; for ProtT5 the reference pooling includes the EOS token). Sequences longer than 2,000 residues were truncated to their first 2,000 residues (0.24%, 244 of 100,128 proteins). An overview of the technical details of the PLMs is given in Table 2 and of their pre-training data in Supplementary Table A1.

**Table 2.** The eleven protein language model embedding spaces compared in this study. All models are bidirectional transformer encoders; for the T5-family models, which are encoder–decoders, only the encoder is used. The embedding of a protein is the mean over its residue embeddings from the last hidden layer of the encoder. Training objectives are masked language modelling (ESM-2, ESM-C, SaProt), span denoising (ProtT5) and amino-acid ↔ 3Di translation (ProstT5). ^†^ProstT5 is ProtT5 fine-tuned on 17 M non-redundant AlphaFold DB structures; the same network is used twice, once with the amino-acid sequence as input (ProstT5) and once with the 3Di sequence (ProstT5-3Di). ^‡^Full encoder–decoder; only the encoder (*≈*1.2 B parameters) is used to produce embeddings.

| **Latent space** | **Architecture** | **Pre-training data** | **Layers** | **Weights [M]** | **Dim.** |
|---|---|---|---|---|---|
| *Input: amino-acid sequence* |  |  |  |  |  |
| ESM-2 8M | BERT | UniRef50 & UniRef90 | 6 | 8 | 320 |
| ESM-2 35M | BERT | UniRef50 & UniRef90 | 12 | 35 | 480 |
| ESM-2 150M | BERT | UniRef50 & UniRef90 | 30 | 150 | 640 |
| ESM-2 650M | BERT | UniRef50 & UniRef90 | 33 | 650 | 1280 |
| ESM-2 3B | BERT | UniRef50 & UniRef90 | 36 | 3000 | 2560 |
| ESM-C 300M | Transformer | UniRef, MGnify & JGI | 30 | 300 | 960 |
| ESM-C 600M | Transformer | UniRef, MGnify & JGI | 36 | 600 | 1152 |
| ProtT5 | T5 encoder | BFD, then UniRef50 | 24 | 3000<sup>‡</sup> | 1024 |
| ProstT5<sup>†</sup> | T5 encoder | BFD & UniRef50, then 17 M AFDB | 24 | 3000<sup>‡</sup> | 1024 |
| *Input: amino-acid sequence + 3Di structural tokens* |  |  |  |  |  |
| SaProt 650M | BERT (ESM-2) | 40 M AFDB seqs. & structures | 33 | 650 | 1280 |
| *Input: 3Di structural sequence* |  |  |  |  |  |
| ProstT5-3Di<sup>†</sup> | T5 encoder | BFD & UniRef50, then 17 M AFDB | 24 | 3000<sup>‡</sup> | 1024 |

### 5.3 Global alignment (Platonic Representation Hypothesis)

The Platonic Representation Hypothesis (PRH) [19] posits that as models grow in capacity and training data, their representations converge towards a shared statistical model of the underlying data, regardless of architecture, objective or input modality. Intuitively, the PRH states that the global geometry of independently trained models becomes more similar with scale.

#### Linear CKA

We measure the global alignment between two latent spaces using the linear centered kernel alignment (CKA) [44]. For column-centered embedding matrices 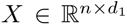 and 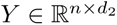 of the same *n* proteins, linear CKA is defined as:

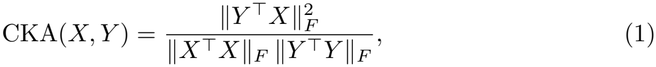

where ‖·‖*_F_* is the Frobenius norm. It ranges from 0 to 1, equals 1 when the two geometries differ only by a rotation and isotropic rescaling. It can be used to compare spaces of different dimensionality (*d*_1_ ≠ *d*_2_). CKA is computed between all 55 pairs of the eleven spaces on the 100,128 pool proteins, with confidence intervals from a bootstrap over proteins (1,000 resamples, 2.5–97.5 percentiles). Within-family and cross-family means average over the 14 pairs that share a model family and the 41 that do not. To visualize the alignment between the PLMs, the eleven spaces are embedded in two dimensions using the multidimensional scaling [45] of the distance matrix 1 − CKA.

#### Calibration of CKA against a permutation null

CKA between two unrelated spaces is not zero: anisotropic spaces, in which most embeddings point in similar directions, align by chance, and this chance alignment has been reported to explain most of the apparent convergence between models in other domains [20]. Following Gröger *et al.* [20], we obtain a null distribution of CKA for each pair by randomly permuting the rows of one embedding matrix (100 permutations), which breaks the pairwise correspondence between proteins across the two spaces while preserving each space’s geometry. Calibrated CKA is then defined as [(observed – null mean) / (1 − null mean)]. Because calibration changed no value by more than 1.3 × 10*^−^*^4^ (Supplementary Fig. 3), observed CKA is reported throughout.

#### Procrustes score

To test whether the global alignment depends on the choice of similarity measure, we also computed the orthogonal Procrustes score for all 55 pairs. For the same column-centred matrices *X* and *Y*, it is defined as

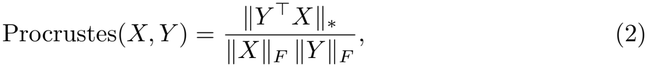

where ‖·‖*_∗_* is the nuclear norm (the sum of the singular values). Intuitively, the score measures how closely *Y* can be rotated onto *X*. For matrices scaled to unit Frobenius norm, it equals 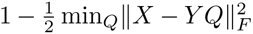, where the minimum is taken over orthogonal matrices *Q*. Like CKA, the score ranges from 0 to 1, is invariant to rotation and isotropic rescaling, and applies to spaces of different dimensionality without padding. Unlike CKA, which sums the squared singular values of *Y ^⊤^X*, it sums the singular values themselves and is therefore less dominated by the directions of highest variance.

#### Significance of the family effect

The 55 pairwise similarities (as measured by linear CKA or the orthogonal Procrustes score) are not independent, because each latent space contributes to ten pairs. We therefore assess the difference between the mean similarity of pairs within the same PLM family and the mean similarity of pairs from different PLM families with a permutation test on the family labels. We assign the eleven latent spaces to five PLM families (ESM-2, five spaces; ESM-C, two; ProstT5, two; ProtT5, one; SaProt, one), giving 12 within-family and 43 cross-family pairs. We keep the similarity matrix fixed, reassign the family labels to the eleven spaces in all 83,160 possible ways that preserve the family sizes, and recompute the difference for each relabeling. The exact one-sided *P* value is the fraction of relabelings, including the observed one, whose difference is at least as large as the observed difference. For linear CKA the within- and cross-family means are 0.61 and 0.43 (*P* = 0.002); for the Procrustes score they are 0.74 and 0.62 (*P* = 2 × 10*^−^*^4^).

#### Geometry of the latent spaces

Following Ethayarajh [46], we measure the anisotropy of a space as the mean cosine similarity between all pairs of unit-normalised embeddings. It is computed as the squared norm of the mean unit embedding, which equals *R*^2^, the square of the mean resultant length. Its spread is quantified by the 5th–95th percentile range of cosine similarities over 200,000 random pairs. Variance concentration is measured as the cumulative explained variance of the first 100 principal components of the centered embeddings.

### 5.4 Structural-confidence axis

Part of the global alignment between spaces is carried by a single direction. In this section, we define that direction and quantify its contribution.

#### Definition and discriminative power

We hypothesize that each PLM latent space contains a direction that separates confidently folded from low-confidence predicted protein structures. To test this, we define the structural-confidence axis *w* in each space as the difference between the mean embedding of low-confidence predicted protein structures (pLDDT *<* 70) and the mean embedding of confidently predicted protein structures (pLDDT ≥ 70). We then scored each protein by its projection onto this direction, i.e. *x* · *ŵ*. We compute the AUROC for separating the two classes by this score with five-fold cross-fitting: we estimate *w* on four folds and score the proteins of the fifth. We assign all orthologs of a gene to the same fold, so that no gene appears in both the training and the test folds. As an upper bound on linear separability, a shrinkage linear discriminant [scikit-learn `LinearDiscriminantAnalysis`, `solver=’lsqr’`, `shrinkage=’auto’`] is fitted and evaluated with the same folds. To show that the axis tracks structural confidence itself rather than protein length or family depth, we compute partial Spearman correlations between the projection score and pLDDT, holding sequence length or UniRef50 family depth (the size of the protein’s UniRef50 cluster) fixed, and between the projection score and each confounder, holding pLDDT fixed. To assess whether this axis is a dominant direction of each space, we compute the share of total variance along *ŵ* on the centered embeddings and along the first principal component, as well as | cos(*w,* PC1)|.

#### Removing the axis

To measure how much of the global alignment is driven by the structural-confidence axis, we compute CKA for each pair of latent spaces twice: once on the original embeddings and once after the axis has been removed from the embeddings. To remove the axis from a latent space, we subtract from every embedding *x* its component along that space’s unit vector *ŵ*,

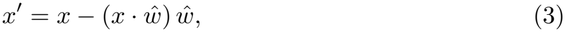

so that the modified embeddings *x^′^* no longer vary along the axis, whereas every other direction is unchanged. We define the share of CKA lost as 1 − CKA_removed_*/*CKA_original_, where 0 means that removing the axis leaves the alignment unchanged and 1 means that no alignment remains. As a control, we remove a random unit direction from each latent space instead of *ŵ* (Fig. 2d).

As an alternative that relies on pLDDT labels instead of removing the axis, we also recompute CKA after removing all low-confidence proteins (pLDDT *<* 70) or all confident proteins (pLDDT ≥ 70). We compare each removal with removing the same number of proteins drawn at random as whole genes, so that ortholog groups are removed or retained together.

### 5.5 Local agreement (Aristotelian Representation Hypothesis)

The Aristotelian Representation Hypothesis [20] posits that independently trained models do not converge on a shared global geometry but do agree on local structure: the same entities are nearest neighbours of one another in every model, even though the arrangement of the space as a whole differs.

#### Mutual kNN similarity

To test this hypothesis in PLM latent spaces, we measure, for every protein and every pair of PLMs, how many nearest neighbours of the protein the two spaces have in common. For a protein *i* and two latent spaces *A* and *B*, let 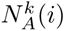 and 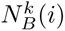 denote the sets of its *k* nearest neighbours by Euclidean distance in each space, excluding *i* itself. The mutual *k*-nearest-neighbour (mKNN) similarity is defined as

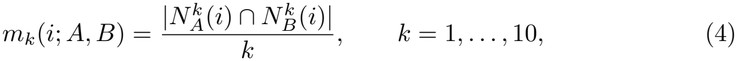

which ranges from 0 (no shared neighbours) to 1 (identical neighbourhoods). For each pair of spaces, we report its mean over proteins,

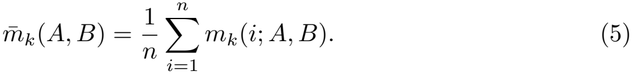

To assess how much of the neighbourhood agreement remains once homologous proteins are excluded as candidates, we mask them, removing them from the candidate set before the *k* nearest are retrieved. Two masks are used: orthologs masked removes proteins sharing the query’s gene name, and detectable homologs masked removes all MMseqs2 hits of the query, which include its orthologs. Note that neighbour-based measures are only meaningful if distances do not concentrate in these high-dimensional spaces, that is, if a protein’s nearest neighbour is distinguishable from its farthest point [30]. We verify this for every protein and latent space by comparing the distance to the nearest neighbour from a different gene with the distance to the farthest point (Supplementary Fig. 6).

#### Orthologs among the neighbours

We hypothesise that the nearest neighbours of a protein are its orthologs and, beyond those, lie its paralogs. To assess this, we first compute ortholog precision and recall at each rank: precision at rank *k* is the fraction of a protein’s *k* nearest neighbours that are its orthologs, and recall the fraction of its orthologs among the *k* nearest, both averaged over proteins. We then compute the same-species enrichment at rank *k*, the fraction of *k*-th neighbours that come from the query’s own species divided by that species’ share of the pool; because the orthologs are in other species, same-species neighbours beyond the ortholog ranks are candidate paralogs.

#### Sequence and structure neighbour baselines

Within an ortholog group, the order of the neighbours may depend on what the PLM takes as input. To explore whether a PLM ranks its neighbours by sequence or by structural similarity, we build two reference neighbour sets for each protein: the ten best within-pool MMseqs2 hits on amino-acid sequence and the ten best on 3Di sequence, ranked by bit score with self-hits removed. The amino-acid set comes from the homolog search described above (`-s 5.7 -e 1e-3 --max-seqs 5000`). The 3Di search uses Foldseek’s 3Di substitution matrix (`mat3di`) for both seeding and scoring, without low-complexity masking (`--mask 0`), with gap open and extension penalties of 8 and 2, and `-s 7.5 -e 1e-3 --max-seqs 5000 --alignment-mode 3`. Because MMseqs2 reports only hits with E ≤ 10*^−^*^3^, a protein can have fewer than ten reference neighbours: 75.4% of the pool have ten on amino-acid sequence and 74.3% on 3Di, whereas 0.5% and 15.5%, respectively, have no hit at all.

To compare each PLM against these references, we compute, for each *k*, the fraction of the *k* nearest neighbours in the PLM’s latent space that are in the structural set minus the fraction that are in the sequence set, so that positive values indicate neighbourhoods closer to the structural than to the sequence ranking. Overlaps at a given *k* are computed only over proteins with at least *k* neighbours in both reference sets (63.9% of the pool at *k* = 10), so that the two references are compared on the same proteins. Because ProstT5 and ProstT5-3Di share weights and differ only in input, their comparison isolates the effect of input from that of training.

#### Local against global agreement

If local agreement beyond homology is independent of global geometry, as the Aristotelian hypothesis implies, it would not correlate with CKA across pairs. To test this, we compute the Spearman correlation across the 55 pairs between mutual kNN overlap at *k* = 10 with detectable homologs masked and linear CKA. Because the 55 values are not independent (each model is part of ten pairs), significance is assessed by a Mantel test of correlation with 10,000 permutations of the model labels. The Mantel test compares two pairwise matrices over the same set of objects: the rows and columns of one matrix are permuted together, which preserves the dependence among pairs that share a model, and the *P* value is the fraction of permutations, including the observed one, whose correlation is at least as large as the observed correlation. The correlation is computed over all pairs and over the cross-family pairs alone.

### 5.6 Representational disagreement

If PLMs agree only on readily accessible signals, the proteins on which they disagree should be those for which such signals are weak. We therefore ask which proteins have inconsistent neighbourhoods across models and how their annotation and structural confidence differ from the rest of the pool.

#### Disagreement score

For each protein *i* and each pair of latent spaces (*A, B*), we count the proteins shared between its ten nearest neighbours in the two spaces, 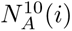 and 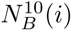. We define representational disagreement as:

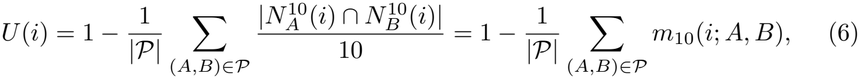

where *P* is the set of the |*P*| = 55 pairs of latent spaces. *U* ranges from 0, when the ten neighbours are the same in every space, to 1, when no neighbour is shared in any pair. For a given pair of spaces (*A, B*), we define a protein as having an inconsistent neighbourhood when at most 2 of its ten neighbours are shared between the two spaces.

#### Annotation and structural confidence of proteins with inconsistent neighbourhood

To relate disagreement to how well a protein is characterised, we use two indicators: the absence of any Pfam or CATH domain, and the per-protein AlphaFold pLDDT. For each pair of spaces, we group proteins by their number of shared neighbours (0–10), and within each group we compute the fraction without a domain, expressed as a fold change over the pool-wide fraction (3.7%), and the median pLDDT. Both quantities are then averaged over the pairs of each modality grouping (sequence/sequence (28 pairs), sequence/AA+3Di (16) and sequence/3Di). Because Pfam and CATH are homology-based, a protein without detectable homologs is unlikely to carry a domain regardless of how PLMs represent it. To separate the two effects, we bin proteins by their number of detectable homologs (0–2, 3–10, ≥ 11). Within each bin, we compare the fraction of proteins lacking a domain among the 10% with the highest *U* to the fraction in the whole bin. Since enrichment is bounded by how many proteins in a bin lack a domain, the largest possible value in a bin is one over its no-domain rate. We repeat this comparison on confident proteins only (pLDDT ≥ 70).

#### Isolation of proteins with inconsistent neighbourhood

A protein with an inconsistent neighbourhood might simply be an outlier in one of the two spaces. To test this, we define isolation of a protein in a space as the distance to its third nearest neighbour from a different gene [47]. This distance is rank-normalized to a percentile within each space, so that spaces with different distance scales are comparable. When comparing a pair of PLMs, we define the isolation of a protein as the mean of its two percentiles, and term the 5% of proteins with the highest values isolated. We then split proteins into the four groups defined by inconsistency and isolation and compute, for each group, the fraction of proteins without a Pfam or CATH domain as a fold change over the pool-wide fraction, pooling the counts over the pairs of each modality grouping. As for the homolog bins above, 95% confidence intervals come from 1,000 bootstrap resamples over ortholog groups. To characterise the nearest neighbour of a protein with an inconsistent neighbourhood, we report four properties of every query’s nearest neighbour in each of the 110 pair–space combinations: whether it has an inconsistent neighbourhood itself, lies in the top 10% of *U*, is a confident protein, or is an ortholog of the query. The percentage of queries whose nearest neighbour has each property is averaged over the 110 combinations and compared between queries with inconsistent neighbourhoods and all other queries.

#### Confidence intervals

All confidence intervals in this section are two-sided 95% percentile intervals (2.5th to 97.5th percentiles) over 1,000 bootstrap resamples of gene groups, the sets of pool proteins sharing a UniProt gene name, so that orthologs are resampled together.

### 5.7 Annotation transfer

Embedding-based annotation transfer assigns a query protein the annotations of its nearest annotated neighbour in a latent space. We ask how well annotation transfer works as detectable homologs are removed, whether agreement between PLMs predicts which transfers are correct, and whether combining the PLMs improves on the best of them.

#### Transfer and scoring

We transfer Pfam and CATH annotations between the proteins of the six proteomes and score each transfer against the protein’s own annotations. Query proteins are the 94,636 pool proteins with at least one Pfam family and, for the CATH annotations, the 77,409 proteins with at least one CATH superfamily; the same proteins serve as queries at the fold level. In each latent space and under each candidate set (all proteins, orthologs masked, detectable homologs masked), a query receives the labels of its nearest annotated neighbour among the kept candidates. We measure transfer quality using the F1 score between the transferred and the true label sets; a query with no annotated candidate receives no transfer and scores 0.

#### Agreement as a confidence signal

Agreement between models measures how consistent the neighbourhood that PLM *a* used for the transfer is across the other latent spaces. For each of the other ten latent spaces, we compute the fraction of the query’s ten nearest neighbours in *a* that are also among its ten nearest neighbours in that space; agreement is the mean of these ten fractions. Equivalently, agreement is 1 − *U* computed over the ten pairs that involve *a*, and it uses no labels.

Agreement requires at least one other PLM. We compare it with three scores that can be computed directly for a single PLM: (1) the distance from the query to its nearest neighbour (the annotation source); (2) the relative distance, that is, this distance divided by the distance to the tenth neighbour of the query that remains after masking; and (3) the number of detectable homologs of the query. For each PLM, we evaluate each score by the AUROC for separating correct from incorrect transfers. We count a transfer as correct when the transferred and the true label sets share at least one label.The evaluation uses queries with at most ten detectable homologs in the pool and, as a stricter setting, at most five. To show that the result doees not depend on the number of homologs within the six proteomes alone, we further bin the queries by the size of their UniRef50 cluster (≤10, 11–50, 51–200, *>*200 sequences; UniRef50 release 2026_03).

#### PLM ensemble

Each of the eleven PLMs proposes the labels of its nearest annotated neighbour, with orthologs or with detectable homologs masked, so that each label receives at most one vote per PLM. The ensemble transfers every label with more than half as many votes as the top-voted label; its confidence is the vote share of the top-voted label. The ensemble is evaluated on the queries for which all eleven PLMs propose a neighbour (93,976 with orthologs masked and 78,932 with detectable homologs masked), and single PLMs are scored on the same queries. Two search-based baselines transfer the labels of the best MMseqs2 hit under the same masking: pairwise sequence search on amino-acid sequences and structure search on 3Di sequences (Methods, “Sequence and structure neighbour baselines”). The difference in mean F1 between the ensemble and the best single PLM is assessed by a paired bootstrap over ortholog groups (1,000 resamples, 95% percentile intervals), with the best single PLM re-selected within each resample.

#### Filtering low-confidence transfers

To test whether confidence can be used to discard unreliable transfers, we rank transfers by confidence and remove an increasing fraction of the least confident ones. The confidence value is the agreement for single PLMs and the vote share for the ensemble. Filtering curves report the mean F1 of the transfers kept at each fraction.

### 5.8 Statistics and reproducibility

Each protein was embedded once by each model; embeddings are deterministic, so there are no technical replicates. The same 100,128 proteins were used in all eleven latent spaces, so comparisons between spaces are paired. All tests are non-parametric (permutation tests, bootstrap intervals and rank correlations) and make no distributional assumptions. The family-label permutation tests for the within- versus cross-family difference in CKA and in the Procrustes score are exact and one-sided over all 83,160 relabelings that preserve the family sizes. The Mantel test of correlation between global alignment and local agreement is reported as an effect size (Spearman’s *ρ* over the 55 pairs, and over the 43 cross-family pairs), note that for this sample size we do not report the corresponding *P* value. Confidence intervals are two-sided 95% percentile intervals from 1,000 bootstrap resamples of gene groups, so that orthologs are resampled together. No correction for multiple comparisons was applied, because only three hypothesis tests were performed (the two family-label tests and the rank correlation between *U* and homolog count) and all are reported.

## Supplementary information

Supplementary Information is available for this paper.

## Acknowledgements

We thank Błażej Banaszewski for fruitful discussions and Dr. Juliette Murris for assistance with the statistical reporting.

## Author contributions

A.X., B.J.S. and K.B. conceived the study. A.X. acquired and analysed the data. B.J.S. and K.B. supervised the project and contributed to the interpretation of the results. K.B. acquired funding. A.X. wrote the manuscript with input from B.J.S. and K.B. All authors read and approved the final manuscript.

## Data availability

The UniProt reference proteomes of the six hominoid species, the Foldseek 3Di strings of their AlphaFold models and the one-protein-per-gene table used to generate the embeddings are available on figshare at https://doi.org/10.6084/m9.figshare.35275393.

## Code availability

All code used in this study is available at https://github.com/BorgwardtLab/plm_representation_hypothesis: the scripts that generate the eleven protein language model embeddings from the proteomes and 3Di strings, and the notebooks that reproduce every analysis and figure in the main text and the supplementary information.

## Correspondence

Correspondence and requests for materials should be addressed to Alexandros Xenos, Bernadette J. Stoltz and Karsten Borgwardt.

## Appendix A Supplementary Tables

**Table A1.** Pre-training data of the eleven PLM latent spaces. Each row is one database used in one training stage; stages are listed in the order in which they were applied. Model sizes within a family share the same data. Redundancy gives the sequence-identity level at which the database was clustered. Sizes are as reported in the original publications and are counted in clusters (cl.) or sequences (seq.), so they are not directly comparable between PLM families.

| Latent space | Stage | Database | Redundancy | Size |
|---|---|---|---|---|
| *Input: amino-acid sequence* |  |  |  |  |
| ESM-2 8M–3B<sup>*</sup> | 1 | UniRef50 (clusters) | 50% identity | ∼43 M cl. |
|  |  | UniRef90 (members) | 90% identity | ∼138 M seq. |
| ESM-C 300M, 600M | 1 | UniRef | 70% identity | 83 M cl. |
|  |  | MGnify | 70% identity | 372 M cl. |
|  |  | JGI | 70% identity | 2 B cl. |
| ProtT5 | 1 | BFD | duplicates removed | 2,122 M seq. |
|  | 2 | UniRef50 | 50% identity | 45 M seq. |
| ProstT5<sup>†</sup> | 1–2 | as ProtT5 |  |  |
|  | 3 | AlphaFold DB | 50% identity<sup>‡</sup> | 17 M seq. |
| *Input: amino-acid sequence + 3Di structural tokens* |  |  |  |  |
| SaProt 650M<sup>§</sup> | 1 | AlphaFold DB | 50% identity | 40 M seq. |
| *Input: 3Di structural sequence* |  |  |  |  |
| ProstT5-3Di<sup>†</sup> | 1–3 | as ProstT5 |  |  |

<sup>\*</sup>Training samples UniRef50 clusters with even weighting and draws a sequence from the UniRef90 members of the sampled cluster; ∼65 M unique sequences are seen over the course of training.
<sup>†</sup>ProstT5 is initialised with the ProtT5 weights and therefore inherits both ProtT5 stages; the same network yields ProstT5 (amino-acid input) and ProstT5-3Di (3Di input). The 17 M proteins give 34 M training samples because each protein is used as amino-acid and as 3Di sequence.
<sup>‡</sup>Followed by structure-based clustering with Foldseek and removal of proteins with pLDDT < 70.
<sup>§</sup>SaProt uses the ESM-2 650M architecture but is trained from scratch.

**Table A2.**
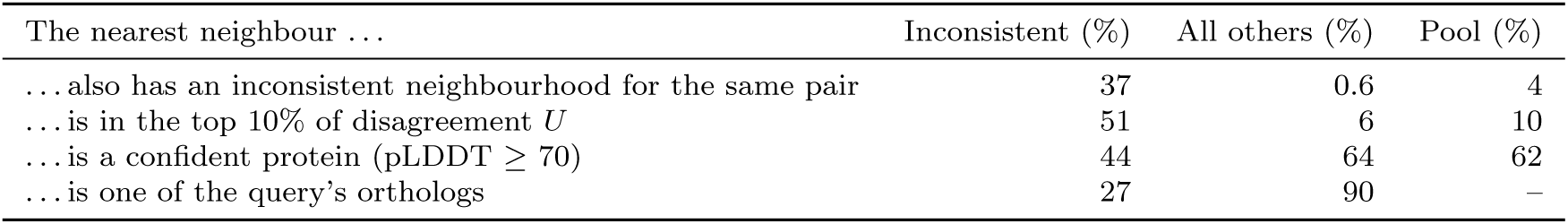
Properties of the nearest neighbour of proteins with inconsistent neighbourhoods. For a given pair of latent spaces, a query protein’s neighbourhood is inconsistent if at most 1 of its 10 nearest neighbours is shared between the two spaces. Each row gives the percentage of query proteins whose nearest neighbour has one of four properties: (i) also an inconsistent neighbourhood, (ii) a disagreement *U* in the top 10% of the pool, (iii) a confident structure (pLDDT *≥* 70) or (iv) being an ortholog of the query. Percentages are shown for queries with inconsistent neighbourhoods (column 2) and for all other queries (column 3); column 4 gives the percentage of all pool proteins with the property (not applicable to orthology, which is relative to the query protein). Percentages are averages over the 55 pairs and, within each pair, over its two latent spaces (110 combinations).

## Appendix B Supplementary Figures

**Supplementary Fig. 1.**
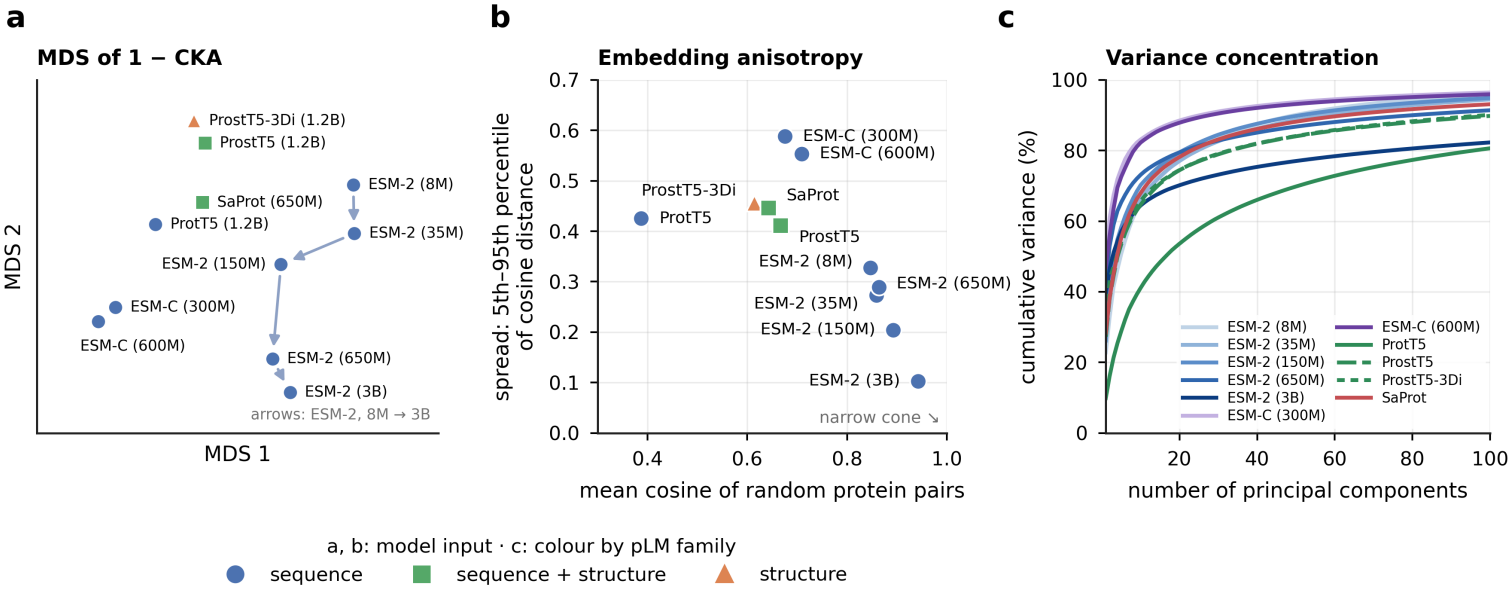
Global geometry is PLM-family specific in alignment and in shape. **a**, Multidimensional scaling of the eleven latent spaces with 1 *−* CKA as the distance (linear CKA on the 100,128 proteins; Fig. 2a). Marker shape and colour mark the input modality (circle, sequence; square, AA+3Di; triangle, 3Di). Arrows trace the ESM-2 scaling series from 8M to 3B parameters. **b**, Embedding anisotropy. The x axis shows the mean cosine similarity over all protein pairs (0 for an isotropic space, 1 when all embeddings point the same way), computed exactly as the squared norm of the mean unit embedding. The y axis shows its spread, the 5th–95th percentile range of cosines over 200,000 random pairs per space. A high mean and a narrow spread indicate that embeddings occupy a narrow cone. **c**, Variance concentration: cumulative share of the total variance explained by the first 100 principal components of each space. Colour marks the model family: blues, ESM-2, graded by scale; purples, ESM-C; green, the T5-derived models, with line style separating ProtT5, ProstT5 and ProstT5-3Di; red, SaProt.

**Supplementary Fig. 2.**
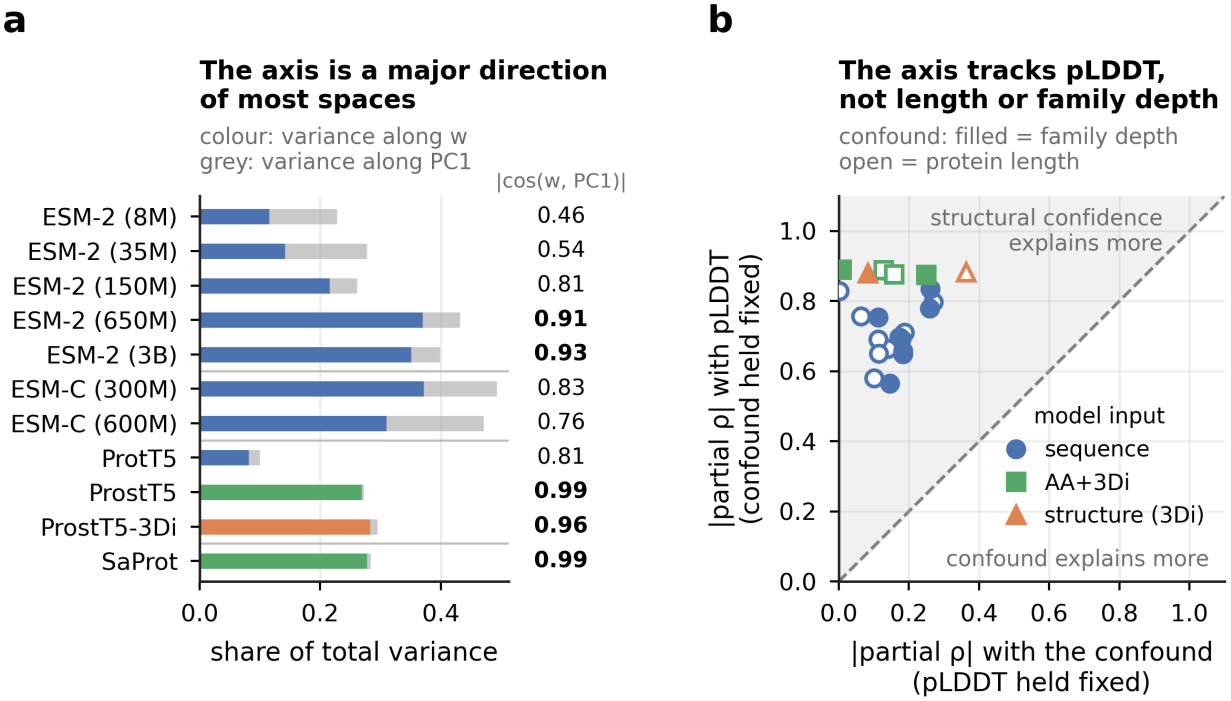
The structural-confidence axis is a major direction of each latent space and tracks pLDDT, not protein length or family depth. **a**, Share of the total variance of each latent space along the structural-confidence axis *w* (coloured bar, overlaid) and along the first principal component (grey bar). Numbers at right shows the *|* cos(*w,* PC1)*|*, bold where *≥* 0.9; *w* coincides with PC1 in the structure-aware spaces and in the large ESM-2 models. Colour marks the input modality. **b**, Partial Spearman correlation between the projection onto *w* and pLDDT, holding a confound fixed (y axis), against the partial correlation with the confound, holding pLDDT fixed (x axis), for sequence length (open markers) and UniRef50 family depth (filled markers); one marker per space and confound (n = 22). All points lie above the diagonal, that is, structural confidence explains more of the projection than either confound. Marker shape and colour mark the input modality.

**Supplementary Fig. 3.**
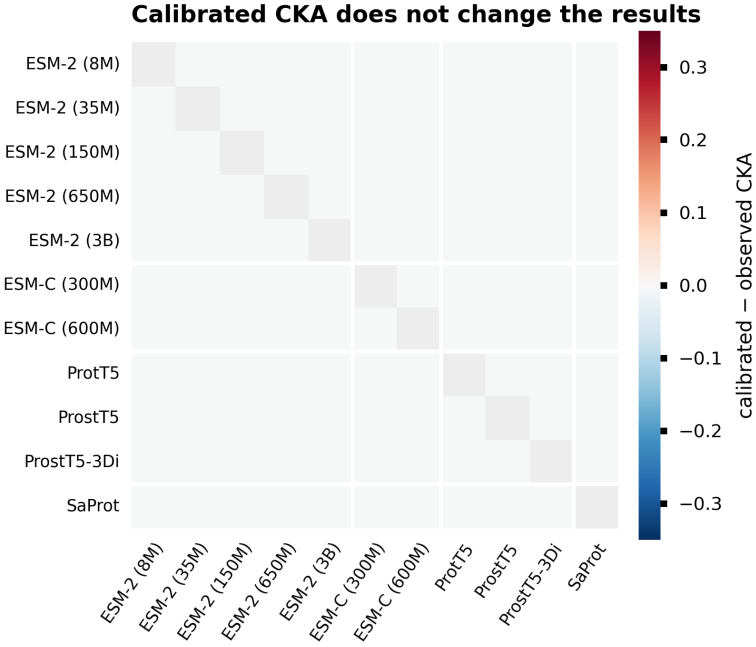
Calibrating CKA against a permutation null does not change the results. Difference between calibrated and observed linear CKA for the 55 pairs of latent spaces, ordered by model family. The null distribution for each pair was obtained from 100 random permutations of the protein order in one space; calibrated CKA is the observed value corrected for the alignment expected under this null (Methods, as in ref. [20]). Alignment between unrelated spaces is negligible at this sample size: the mean null CKA is at most 2.2 *×* 10*^−^*^4^, every observed value exceeds all 100 permutations (*p <* 0.01 for all 55 pairs), and no calibrated value differs from the observed one by more than 1.3 *×* 10*^−^*^4^. The colour scale spans *±*0.35, the range of differences reported in other domains.

**Supplementary Fig. 4.**
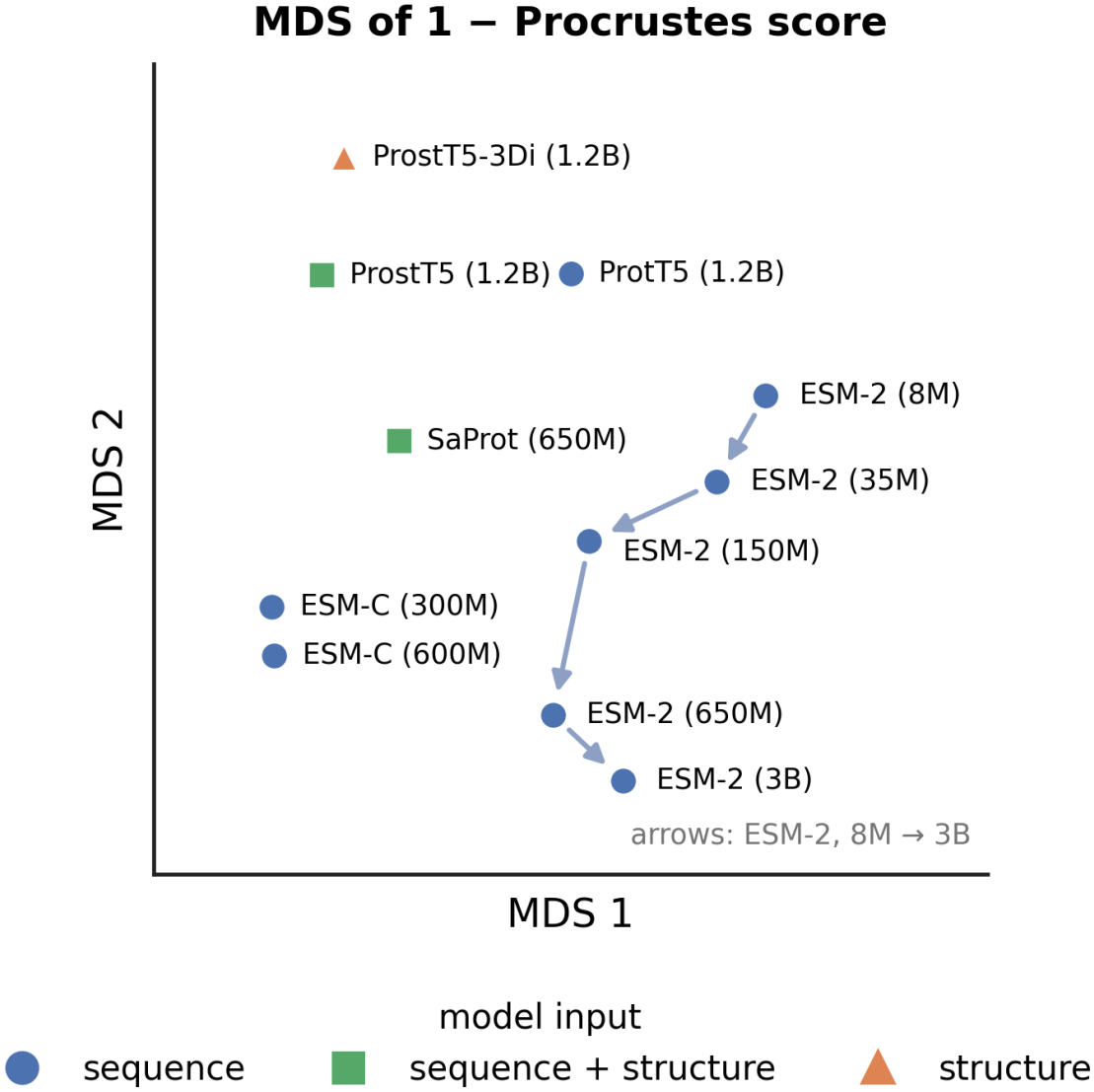
The orthogonal Procrustes score reproduces the family structure of the global alignment. Multidimensional scaling of the eleven latent spaces with 1 *−* Procrustes as the distance (orthogonal Procrustes score on the 100,128 proteins; Methods, equation (2)). Marker shape and colour indicate the input modality (circle, sequence; square, AA+3Di; triangle, 3Di). Arrows trace the ESM-2 scaling series from 8M to 3B parameters. Across the 55 pairs of spaces, the Procrustes score and linear CKA (Fig. 2a) have a Spearman’s *ρ* of 0.85.

**Supplementary Fig. 5.**
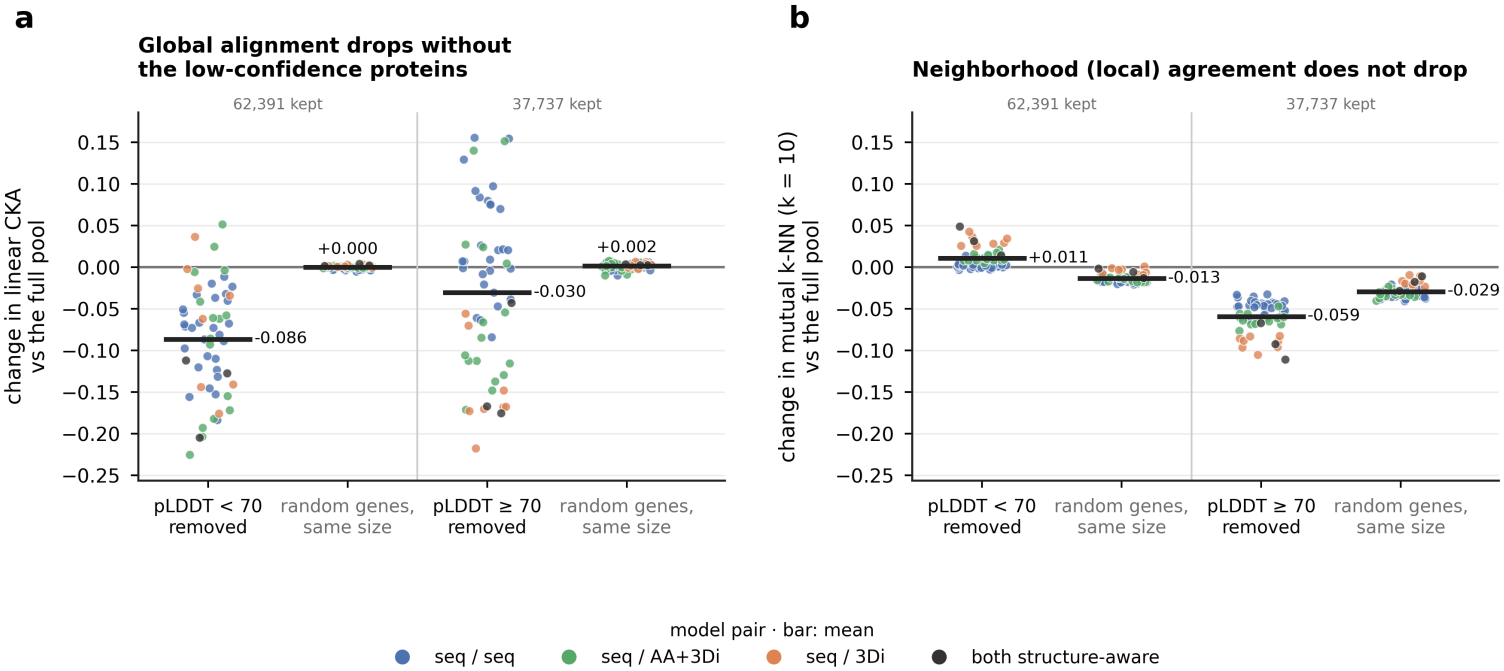
Removing low-confidence proteins lowers global alignment but not local agreement. Change in alignment relative to the full pool of 100,128 proteins after removing a protein set, for each of the 55 pairs of latent spaces (one point per pair, coloured by modality pairing; bar, mean over pairs). The left half of each panel removes the low-confidence proteins (AlphaFold mean pLDDT *<* 70), leaving 62,391 proteins). The right half removes the confident proteins (pLDDT *≥* 70), leaving 37,737 proteins. Each removal is compared with a removal of the same number of proteins drawn at random as whole genes, so that ortholog groups are removed or retained together. **a**, Change in linear CKA. Mean change after removing the low-confidence proteins, *−*0.086 (random removal, 0.000); after removing the confident proteins, *−*0.030 (random, +0.002), with pairs of a sequence-only and a structure-aware space rising by up to 0.15. **b**, Change in mutual *k*-nearest-neighbour similarity at *k* = 10. Mean change after removing the low-confidence proteins, +0.011 (random, *−*0.013); after removing the confident proteins, *−*0.059 (random, *−*0.029).

**Supplementary Fig. 6.**
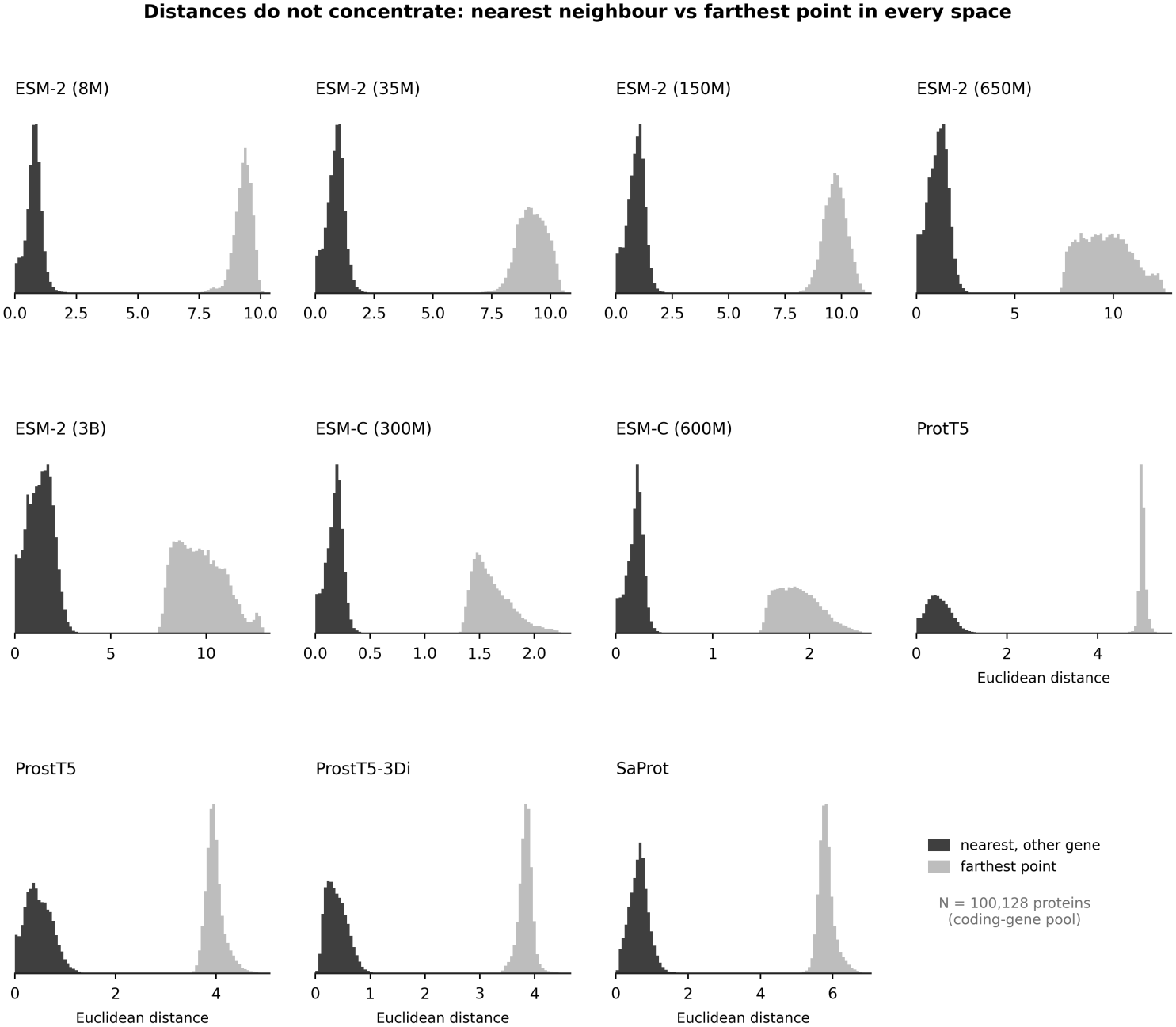
Distances do not concentrate in any latent space. For each of the 100,128 proteins and each latent space, the Euclidean distance to its nearest neighbour from a different gene (dark) and to its farthest point (light). Proteins of the same gene, that is, orthologs and isoforms, are excluded because they lie at near-zero distance and would make the separation trivial. Distances are on different scales in different spaces and are not comparable across panels.

**Supplementary Fig. 7.**
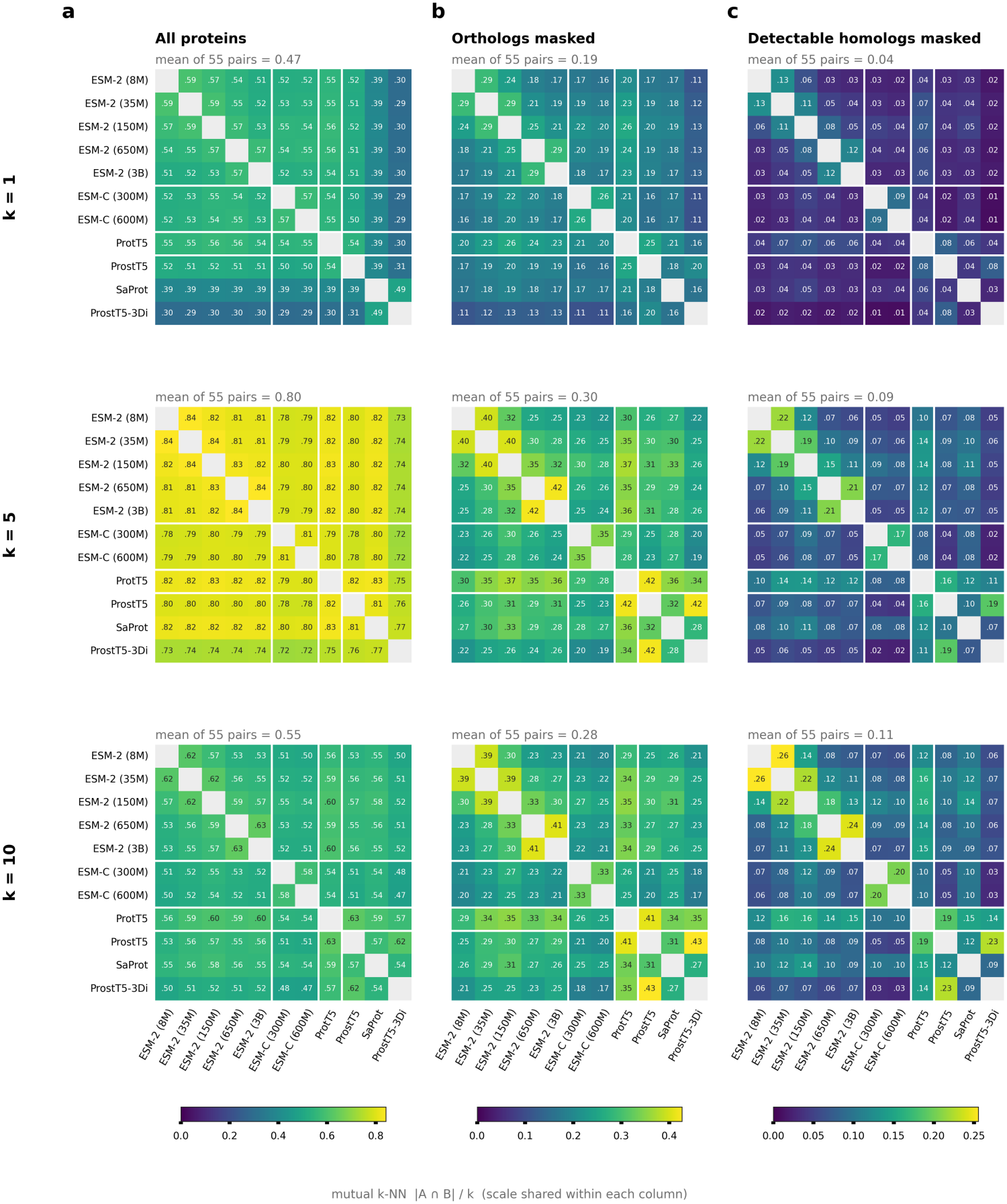
Neighbourhood overlap for every pair of latent spaces. Mutual *k*-nearest-neighbour similarity, *|A ∩ B|/k*, averaged over the 100,128 proteins, for each of the 55 pairs of latent spaces (one cell per pair; the matrices are symmetric). Rows show *k* = 1, 5 and 10 and columns show the candidate set: **a**, all proteins; **b**, orthologs masked (shared UniProt gene name); and **c**, detectable homologs masked (any MMseqs2 hit, E *<* 10*^−^*^3^, symmetrised). Spaces are ordered by model family. The mean over the 55 pairs is given above each matrix. The colour scale is shared within a column and differs between columns.

**Supplementary Fig. 8.**
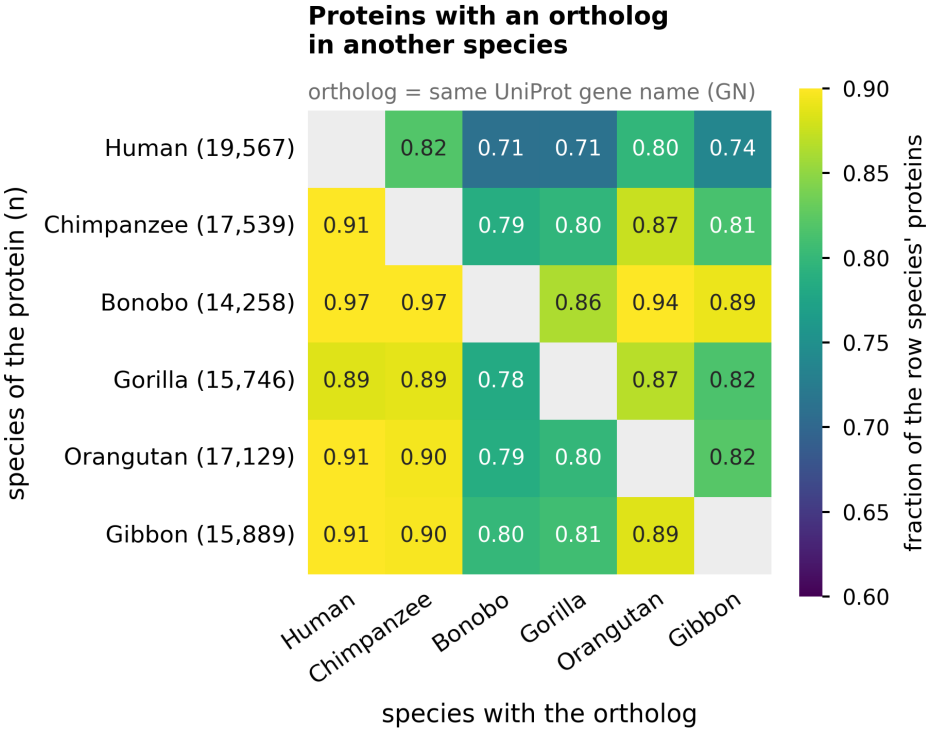
Ortholog coverage between the six *hominoid* proteomes. Each cell shows the fraction of the proteins of a given species (row) that have an ortholog in another species (column), with orthologs defined by a shared UniProt gene name; n per row gives the number of proteins of that species in the analysis pool. The matrix is asymmetric because the species differ in the number of genes represented. Most proteins therefore have an ortholog in every other species, that is, up to five in total.

**Supplementary Fig. 9.**
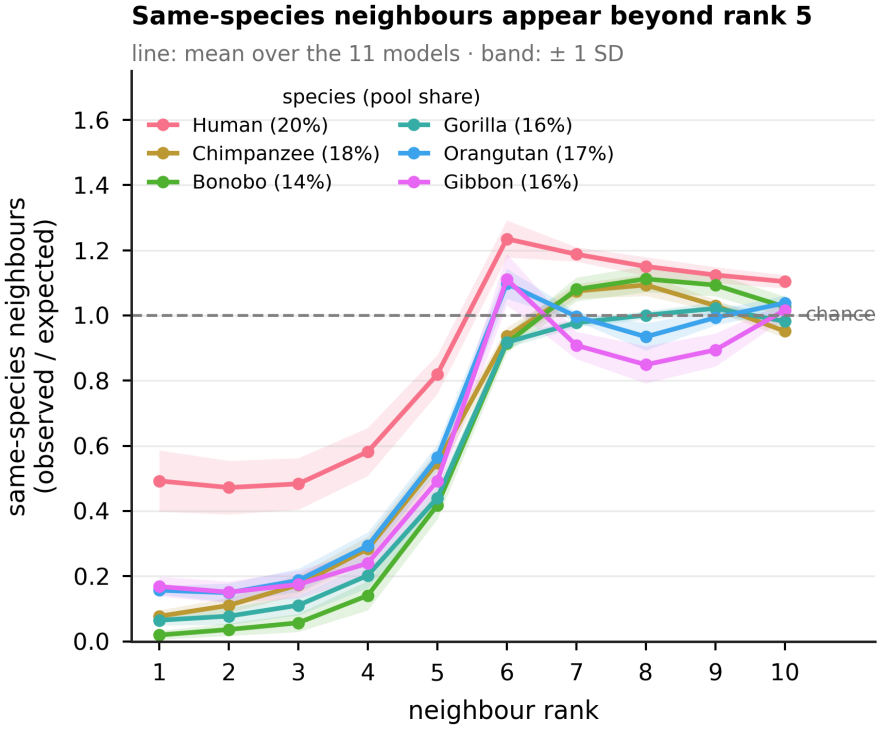
Same-species neighbours are depleted at ranks 1–5 and enriched beyond. Enrichment of neighbours from the query’s own species at each neighbour rank, computed as the observed fraction divided by the fraction expected if neighbours were drawn at random from the pool, the species’ pool share (in parentheses). Each line shows the mean enrichment over the eleven PLMs for one query species, with the band giving *±*1 s.d. across PLMs. The dashed line shows the frequency of same-species neighbours expected by chance, an enrichment of 1.

**Supplementary Fig. 10.**
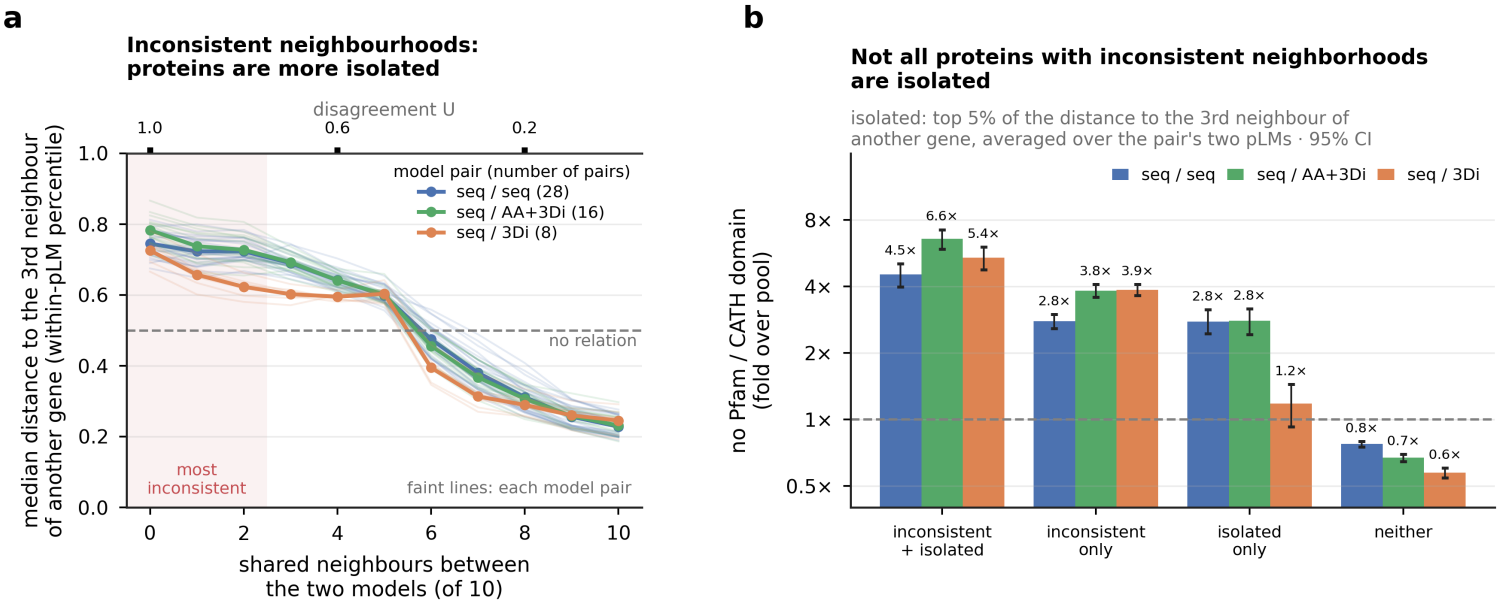
Proteins with inconsistent neighbourhoods are more isolated, but isolation does not account for their missing annotation. Isolation of a protein in a latent space is measured by the distance to its third nearest neighbour, excluding proteins of the same gene. To account for the different distance scales of the spaces, this distance is expressed as a percentile within each space. For a pair of latent spaces, a protein’s isolation is the mean of its two percentiles. A neighbourhood is inconsistent for a pair when at most 2 of the 10 nearest neighbours are shared, that is, a per-pair *U ≥* 0.8. **a**, Median isolation against the number of shared neighbours between the two spaces, with the corresponding per-pair *U* on the top axis. Thick lines are averages over the pairs in each modality grouping (sequence/sequence, n = 28; sequence/AA+3Di, n = 16; sequence/3Di, n = 8) and faint lines show individual pairs. The dashed line marks the percentile expected if isolation and disagreement were unrelated (0.5), and the shaded band marks inconsistent neighbourhoods. **b**, Enrichment for missing domain annotation (fraction of proteins without any Pfam or CATH domain, divided by the pool-wide fraction) in four groups of proteins: simultaneously inconsistent and isolated (top 5% of isolation), inconsistent only, isolated only, and neither, averaged over the pairs in each modality grouping. Error bars show 95% confidence intervals from 1,000 bootstrap resamples of gene groups (proteins sharing a UniProt gene name). The dashed line marks the pool rate, a fold change of 1.

**Supplementary Fig. 11.**
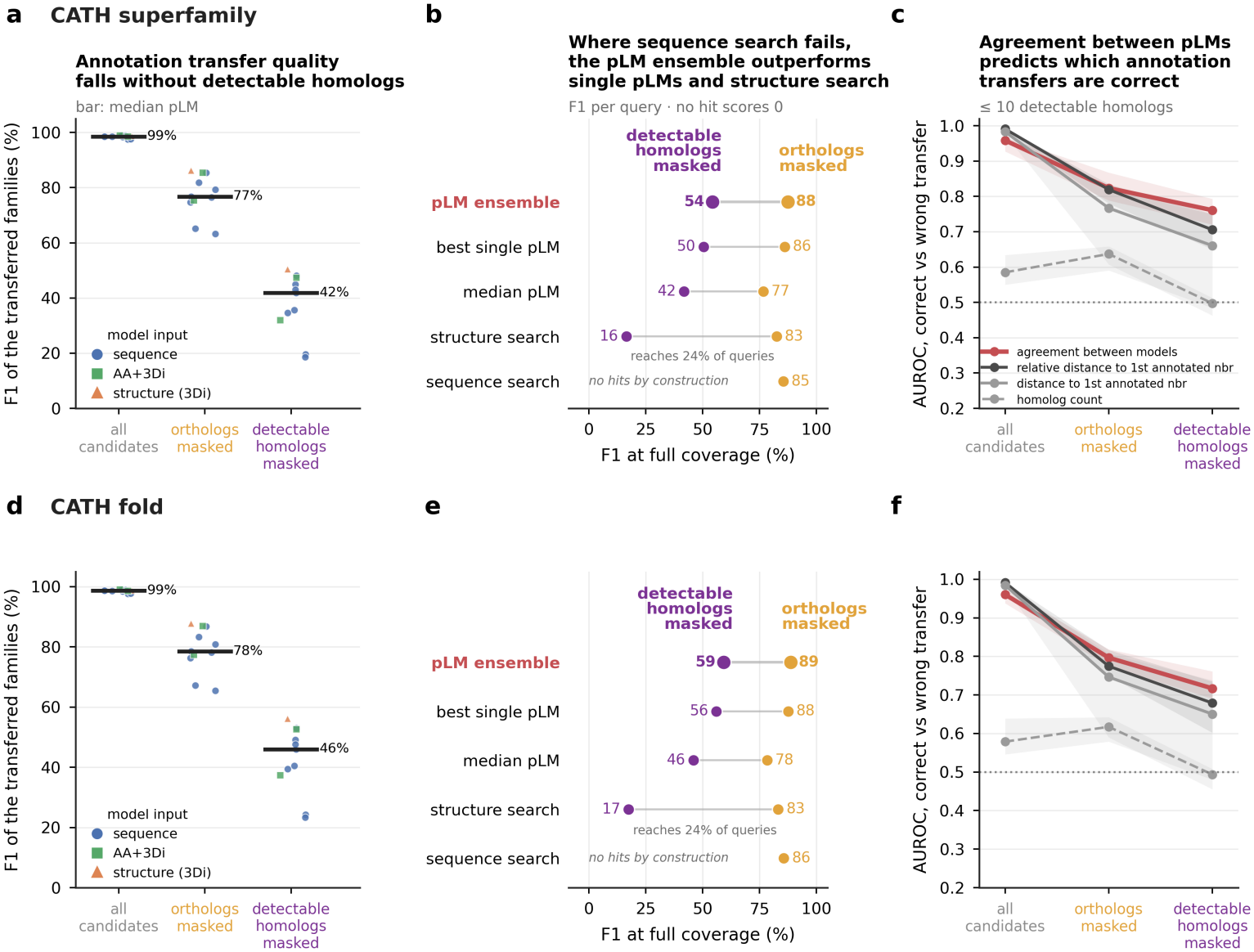
Annotation transfer of CATH superfamilies and folds depends on detectable homologs as Pfam transfer does. Panels repeat the analyses of Fig. 5 with CATH superfamilies (**a**–**c**) and CATH folds (**d**–**f**) as the transferred labels; queries are the pool proteins with at least one CATH annotation. **a**,**d**, Transfer quality of each PLM, scored by the F1 between transferred and true labels, under the three candidate sets. Points show the median F1 per PLM, coloured by input modality, and bars the median over the eleven PLMs (99, 77 and 42 for superfamilies; 99, 78 and 46 for folds). **b**,**e**, F1 at full coverage of the PLM ensemble, the best single PLM, the median single PLM, structure search (MMseqs2 on 3Di) and pairwise sequence search, with detectable homologs masked (purple) and with orthologs masked (orange). Sequence search has no hits by construction when detectable homologs are masked; a query without a hit scores 0. Note that confidence intervals are narrower than the markers and are therefore reported here rather than drawn: ensemble minus best single PLM, from a paired bootstrap over ortholog groups, is +3.7 F1 (95% CI 3.2–4.1) for superfamilies and +2.9 (2.5–3.4) for folds with detectable homologs masked. **c**,**f**, AUROC for predicting whether a transfer is correct (at least one label correct) on queries with *≤* 10 detectable homologs, for the four confidence scores of Fig. 5c. The line shows the median over the eleven PLMs and the band shows the range.

**Supplementary Fig. 12.**
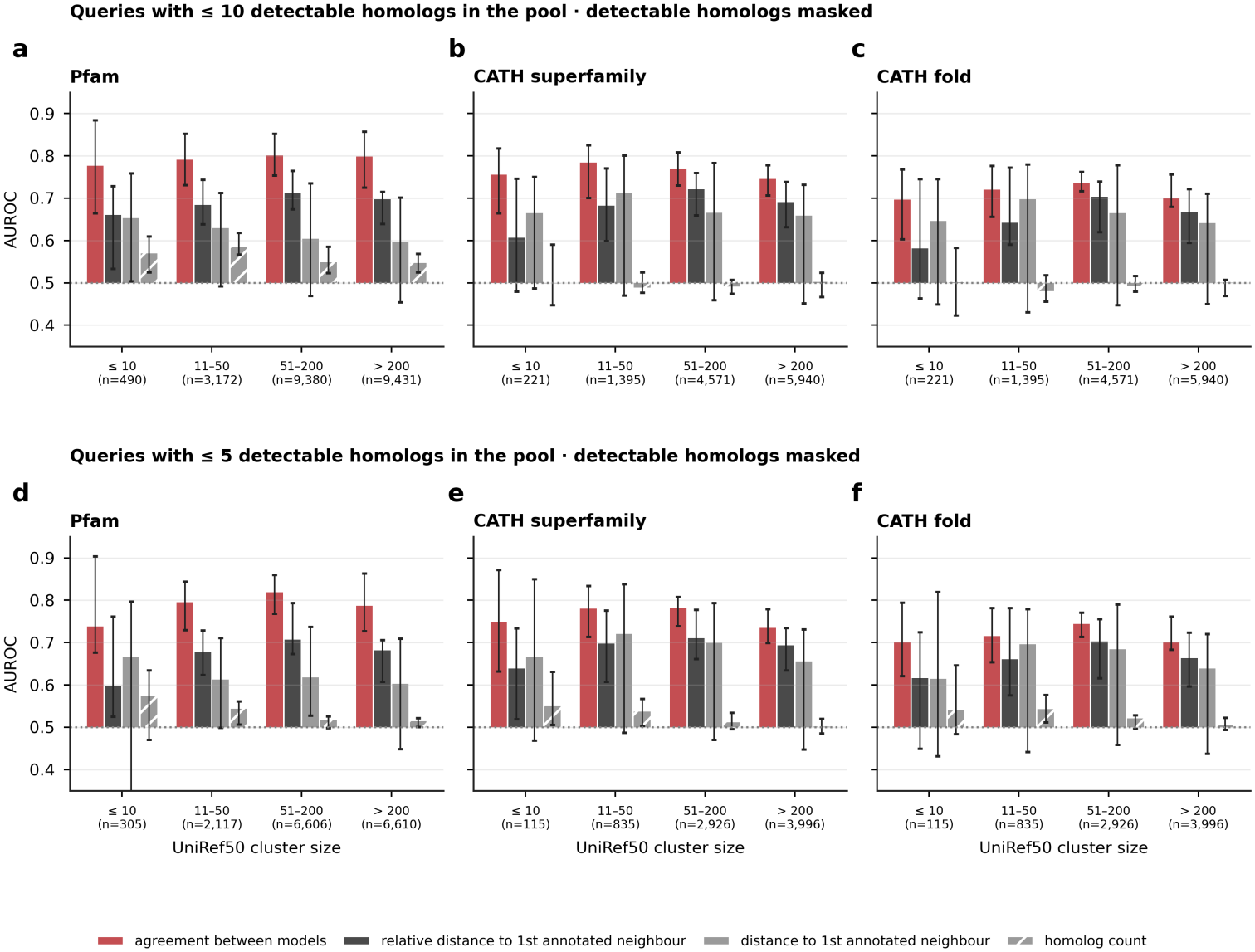
Agreement between models remains the best confidence score when queries are stratified by UniRef50 cluster size. Bars show the AUROC for predicting whether a transfer is correct (at least one label correct) with detectable homologs masked, for the four confidence scores of Fig. 5c. Queries have *≤* 10 (**a**–**c**) or *≤* 5 (**d**–**f**) detectable homologs in the pool and are binned by the size of their UniRef50 cluster (*≤* 10, 11–50, 51–200 or *>* 200 sequences; n per bin below the axis). Panels **a**,**d** show the AUROC for Pfam families, **b**,**e** for CATH superfamilies and **c**,**f** for CATH folds. Bars show the median over the eleven PLMs and error bars the range. The dotted line marks random chance (AUROC 0.5).

**Supplementary Fig. 13.**
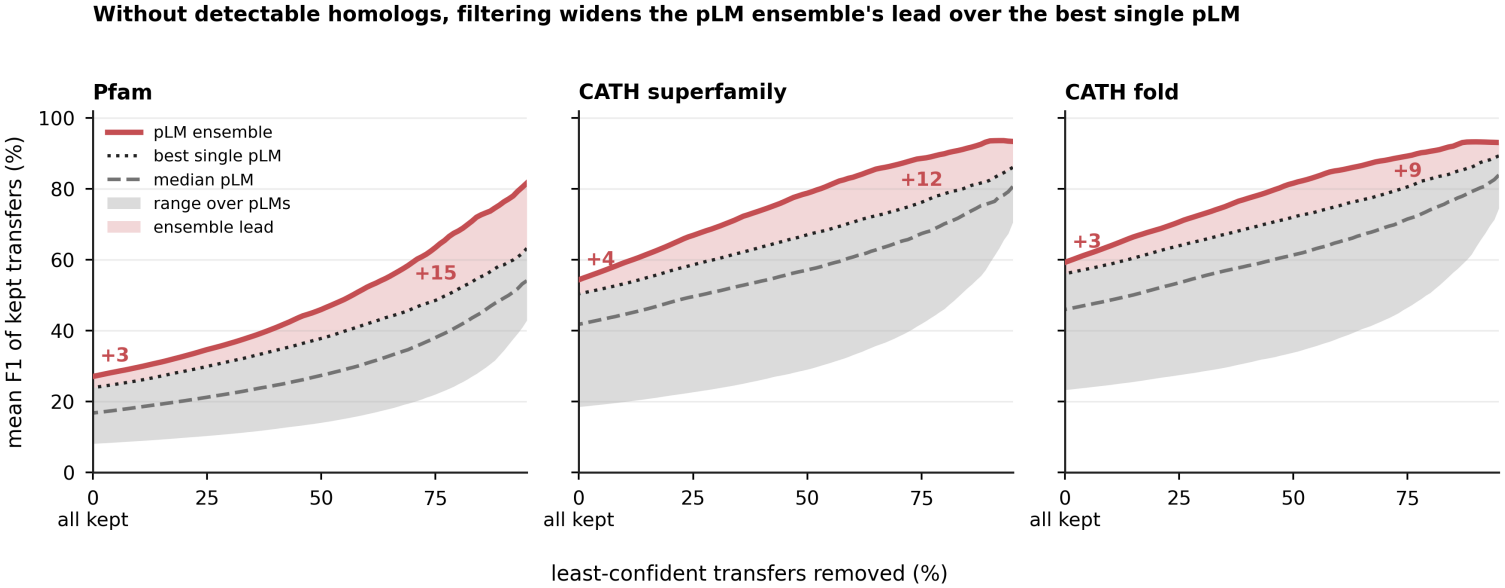
Filtering by agreement widens the ensemble’s lead over the best single PLM. Transfers with detectable homologs masked are ranked by confidence and the least-confident fraction removed; the y axis shows the mean F1 of the transfers kept. For single PLMs, confidence is agreement between models, that is, the share of the query’s ten nearest neighbours that the other PLMs also retrieve. For the PLM ensemble, it is the vote share of the top-voted family (the fraction of the eleven PLMs that propose it). Panels show Pfam families, CATH superfamilies and CATH folds. The red line shows the PLM ensemble, the dotted line the best single PLM, the dashed line the median PLM and the grey band the range over the eleven PLMs. The red band marks the ensemble’s lead, with its value printed at 0% and 75% removed.

**Supplementary Fig. 14.**
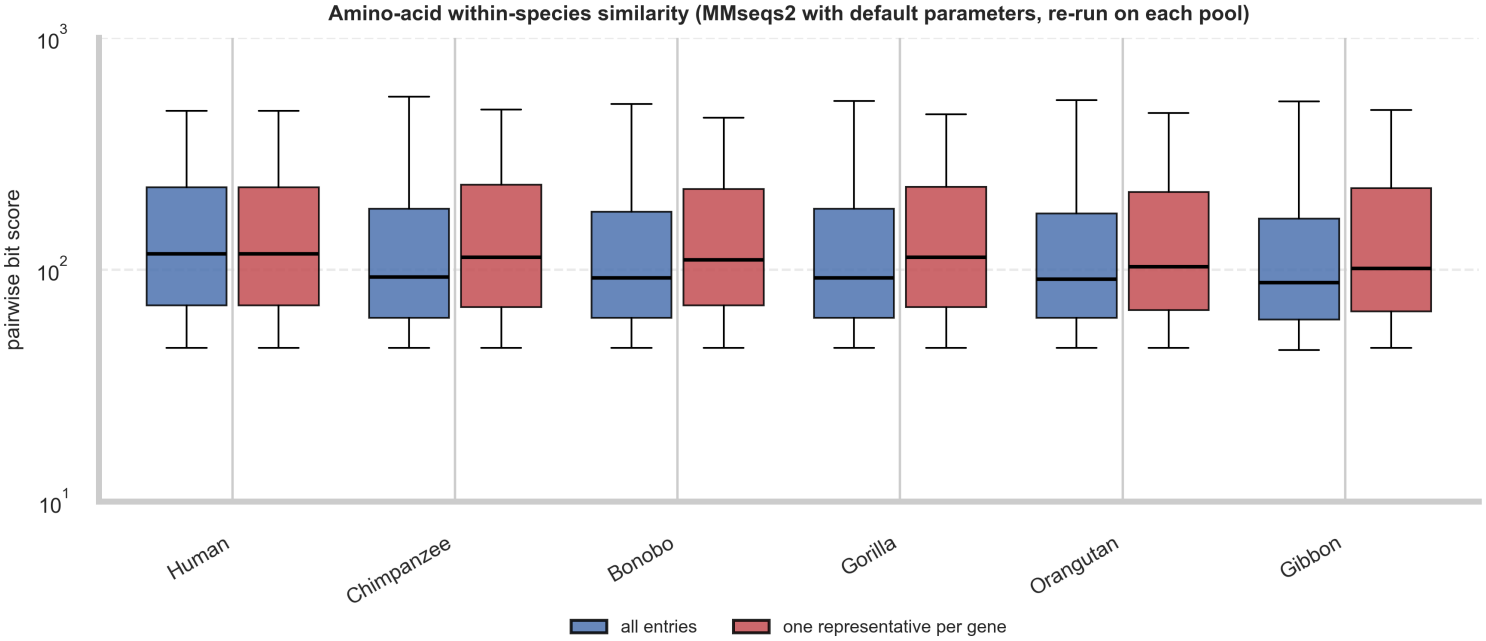
One representative per gene equalises within-species similarity across the six proteomes. Distribution of pairwise within-species similarity for each proteome, computed on all entries with a predicted structure (blue) and on one representative per gene (red). Each value is one unordered protein pair reported by an all-against-all MMseqs2 search within the species (version 18-8cc5c, default parameters: `-s 5.7`, E *≤* 10*^−^*^3^, at most 300 hits per query), with self-hits removed and reciprocal hits merged, keeping the higher bit score. The search was re-run on each set rather than filtered from one search, because the per-query hit cap makes the retained hits depend on the database. Boxes show the median and interquartile range and whiskers the 5th–95th percentiles; outliers are not drawn. Bit scores are on a log scale.

**Supplementary Fig. 15.**
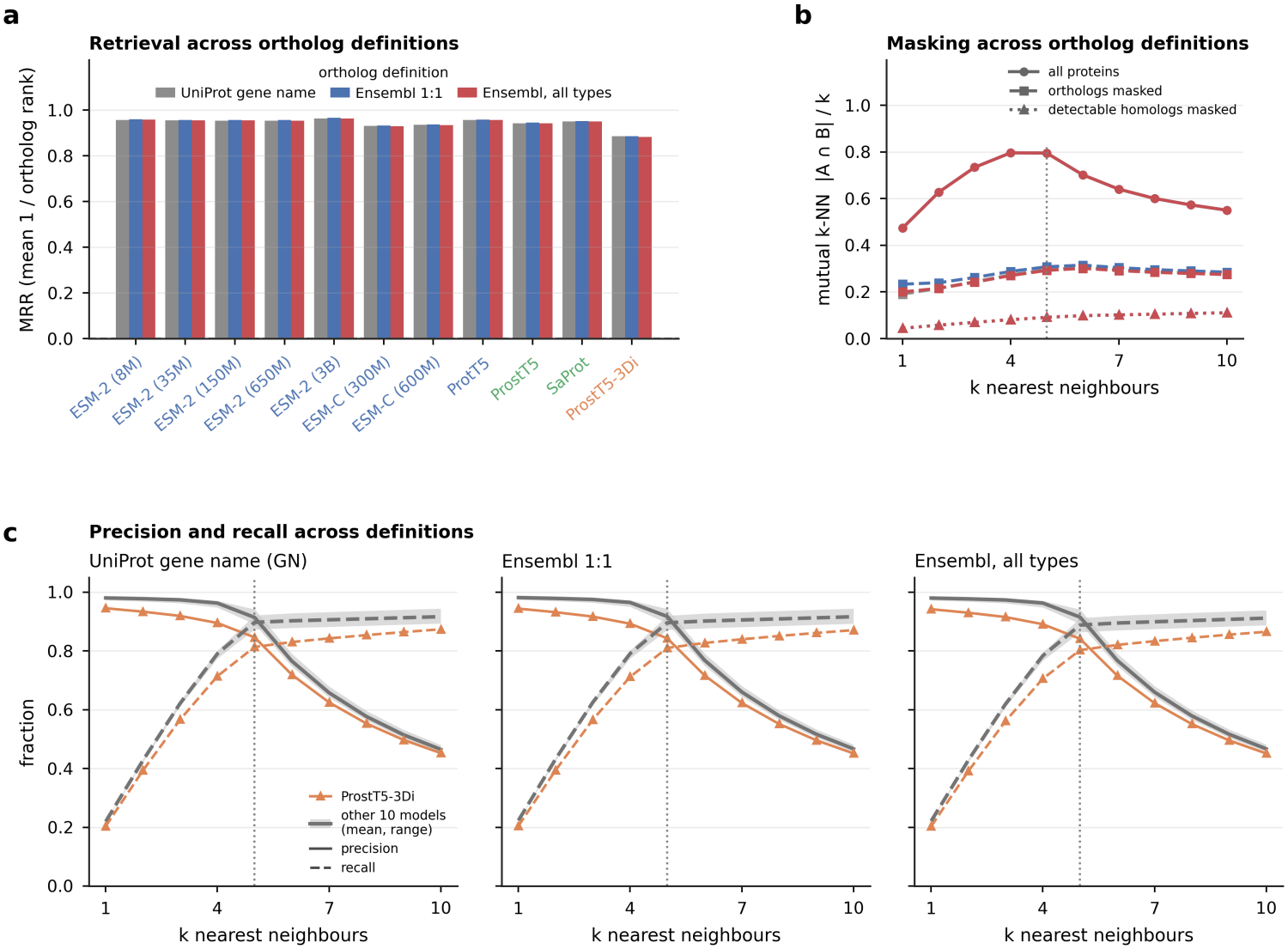
Ortholog results are robust to the ortholog definition. Three definitions are compared: shared UniProt gene name (used throughout), Ensembl Compara one-to-one orthologs, and Ensembl Compara orthologs of all types (one-to-one, one-to-many and many-to-many). **a**, Ortholog retrieval per PLM. For each protein and each other species in which it has an ortholog, the proteins of that species are ranked by distance to the query, and the reciprocal rank of the nearest ortholog is reported; bars show the mean over all such protein–species cases (1 when the ortholog is always the nearest protein of its species). Model names are coloured by input modality. **b**, Mutual *k*-nearest-neighbour similarity for *k* = 1–10, averaged over all 55 pairs of latent spaces, under each definition, with all proteins as candidates (circles), orthologs masked (squares) and detectable homologs masked (triangles); colour marks the definition as in **a**. The vertical line marks *k* = 5, corresponding to one ortholog in each of the other five species. **c**, Precision (solid) and recall (dashed) of orthologs among the *k* nearest neighbours under each definition. ProstT5-3Di is shown separately (orange) because it has the lowest ortholog recall; the dark line and band show the mean and range of the other ten PLMs. The vertical line marks *k* = 5.

